# Towards Standardized Microfluidic Deformability Cytometry: Robust Chips and Microgel Reference Beads

**DOI:** 10.64898/2026.11.29.769996

**Authors:** Ruchi Goswami, Felix Reichel, Sandra Garcia-Rey, Aldo R. Boccaccini, Jochen Guck, Salvatore Girardo

## Abstract

Measurement reproducibility and comparability remain major challenges in microfluidic-based deformability cytometry (DC), limiting its broader adoption and clinical translation. DC measurements are highly sensitive to chip geometries, flow conditions and experimental variability, yet robust strategies for validating measurement reliability are still lacking. Here, we present a practical strategy to improve measurement reliability in microfluidic DC by combining a reusable microfluidic chip with deformable reference particles that report the mechanical environment experienced by cells during measurement. This approach addresses two key sources of variability: chip-induced changes in flow conditions and the lack of standardized tools for measurement validation. As a practical implementation, we demonstrate this strategy using microfluidic chips fabricated from the fluorinated thermoplastic tetrafluoroethylene–hexafluoropropylene–vinylidene fluoride (THV). Compared to conventional polydimethylsiloxane (PDMS) chips, THV provides mechanically robust and reusable chips, suitable for real-time deformability cytometry (RT-DC), while also supporting the reliable and reproducible microfluidic production of polyacrylamide microgel beads with well-defined size and elasticity. These beads serve as deformable mechanical reference probes for validating RT-DC measurements. Applying this combined approach of a reusable chip and reference beads to blood measurements, we show that it supports reliable assessment of blood physical phenotypes by RT-DC. Together, our results demonstrate a general and accessible strategy that contributes toward improved measurement reliability and comparability in microfluidic DC, providing a practical step toward standardized operation across laboratories. The methods presented here can be readily implemented in most laboratories and provide a scalable route for translating microfluidic DC applications, thanks to the compatibility of THV with injection molding manufacturing approaches and the potential for parallelized microgel bead production.

## 1. INTRODUCTION

Mechanical properties of cells such as stiffness, deformability, and viscoelasticity play a pivotal role in defining their physiological state and functional behavior (1–4), contributing to understanding how cells sense and respond to their microenvironment. For instance, immune cell activation involves cytoskeletal remodeling that alters deformability and motility (5, 6), cancer cells exhibit mechanical softening that facilitates invasion and metastasis (7–9), and in hematological disorders such as malaria, sickle cell disease, or hereditary spherocytosis, changes in red blood cell elasticity directly impair circulation and oxygen transport (10). As such, mechanical phenotyping of cells has emerged as a promising approach to provide label-free measurement techniques for diagnosis, prognosis, and therapeutic monitoring.

Real-time deformability cytometry (RT-DC) offers a high-throughput technology for mechanical phenotyping of single cells in microfluidic flow (11, 12). In RT-DC, cells experience hydrodynamic stress within microchannels, and they are imaged by high-speed brightfield imaging, allowing automated and real time extraction of intrinsic physical parameters such as deformation, size, and brightness at rates of thousands of cells per second (13). This unique combination of throughput, quantitative readout, and experimental simplicity has positioned RT-DC as a powerful platform for detecting subtle mechanical changes across cell populations and for emerging clinical applications.

While RT-DC has demonstrated clinical relevance (14, 15), its broader adoption is limited by the lack of standardized measurements and reliable reference standards. A key challenge lies in the reliance on PDMS-based microfluidic chips. Although PDMS-based chips offer several advantages, including optical transparency, ease of molding, biocompatibility, and the broad availability of established chip designs and protocols, these benefits must be weighed against their limited mechanical and chemical robustness. In particular, PDMS can deform under elevated pressures (16) and absorbs organic solvents (17), limiting chip reusability and leading most DC technologies to rely on disposable PDMS chips. Despite advances in manufacturing precision and quality check of produced batch, chip-to-chip variability remains a challenge. Even small differences in the dimensions and profile of the main narrow deformation channel can alter flow conditions, compromise reproducibility within and across laboratories, and ultimately hinder the standardization of DC.

Switching to reusable chips could help mitigate this variability, but geometric reproducibility alone is insufficient to ensure reliable measurement readouts. Accurate DC measurements rely on monitoring flow and environmental conditions, which can be affected by factors such as pump fluctuations, temperature, medium properties, and partial channel clogging. Flow monitoring is commonly achieved using external sensors mounted along the tubing, such as inline pressure or flow sensors, which provide direct and quantitative measurements of flow rate, velocity, and shear stress and permit real-time detection of deviations from the desired conditions. However, these sensors do not capture local variations experienced by cells within complex microchannel geometries. Alternatively, sensors integrated directly within the microfluidic chip can probe local flow conditions more directly, but their integration may be incompatible with optical access, limiting real-time imaging and optical detection.

Optical methods, including particle image velocimetry (PIV) (18, 19) and particle tracking velocimetry (PTV) (20–22) using fluorescent or non-fluorescent rigid tracer particles, enable mapping of velocity fields and assessment of flow uniformity. However, these approaches require specialized equipment and image analysis, and may not detect subtle changes in mechanical stress. Embedded temperature (23, 24) or refractive index sensors (25) can track variations in medium properties, yet they cannot directly report on the mechanical stresses affecting cells. In this context, deformable particles have emerged as passive mechanical probes, reporting the effective mechanical environment by deforming in the flow according to their known size and elasticity (26). Deviations from expected deformation can reveal changes in flow conditions, medium properties, or channel geometry, providing an indirect but physiologically relevant assessment of measurement reliability that complements conventional sensing approaches. Polyacrylamide (PAAm) microgel beads are particularly well-suited for this purpose, because of their tunable size and elasticity, biocompatibility, and their widespread use in mechanobiology applications, where they are frequently used to validate new methods (27).

However, moving from method validation to measurement validation requires beads with highly reproducible properties, as variability in bead size or mechanical properties directly translates into uncertainty in the measured values and makes it difficult to distinguish instrumental performance from sample-to-sample variability. Implementing a standardized and reproducible production of microgel beads that can be adopted across different laboratories is therefore pivotal to enable their use in combination with DC technologies for measurement validation. Droplet microfluidics is well-suited for this task, as it offers precise control over droplet size and composition while supporting scalable production of microgel particles with tunable mechanical properties.

Nevertheless, several challenges remain. Microscale phenomena can significantly affect bead properties, and PDMS-based droplet generators are subject to limitations similar to those of DC chips, including channel deformability under pressure, molecule absorption, and potential flow instabilities over time. In addition, stable production of water in oil droplets requires surface functionalization of the microchannel walls to control wettability. In this context, surface functionalization of droplet-generation chips can itself introduce significant sources of instability and chip-to-chip variability: small differences in coating chemistry, surface coverage, or aging can alter wettability, interfacial tension, and flow resistance, leading to variations in droplet breakup, size distribution, and ultimately bead properties (28, 29).

Together, these considerations highlight that robust and reusable DC chips, along with the consistent production of mechanical reference particles, are essential for advancing reproducible and standardized DC measurements across laboratories and applications. Addressing these challenges requires materials alternative to PDMS that combine optical transparency with enhanced mechanical resistance and fabrication processes that are simple and accessible to any laboratory, enabling widespread adoption of this approach.

Among the wide range of materials available for rapid prototyping of microfluidic chips, fluorothermoplastics fulfill these requirements by offering enhanced mechanical stability, solvent resistance, and long-term durability. They can be easily molded using soft lithography (30), making them accessible to any laboratory, and also support mass production through injection molding, providing a clear pathway for technology translation and widespread application (31). In particular, we have identified tetrafluoroethylene–hexafluoropropylene–vinylidene fluoride (THV) as an ideal choice. Unlike PDMS, THV maintains structural stability under elevated pressures, allowing both chip reusability and consistent flow conditions during extended operation. Furthermore, the intrinsic fluorophilic nature of THV makes it well-suited for the microfluidic production of PAAm microgel beads, permitting pre-gel droplets to be generated in fluorinated oil without any prior chip functionalization (29, 32). Collectively, these features make THV uniquely suited for the standardization of DC.

Here, we developed a microfabrication approach based on soft lithography and thermally assisted bonding for the production of monolithic THV chips, suitable for both RT-DC measurements and microgel bead production. Pump-to-chip interface via standard press-fit connection was feasible in THV chips, providing watertight connections capable of withstanding applied pressures up to 7.4 bar. Furthermore, we show that the optical properties of THV chips support robust on-chip cell detection and image-based analysis, comparable to PDMS-based chips. Importantly, the mechanical robustness and fluorophilic surface properties of THV allow continuous and reproducible production of PAAm microgel beads with well-defined size and elasticity, making them suitable as mechanical reference particles for RT-DC measurements. Finally, we performed blood measurements using RT-DC by combining the THV-based fluidic module with PAAm microgel beads dispersed in the blood sample. This demonstrates the reliable assessment of the blood physical phenotype and provides a corresponding validation of the measurement conditions.

The methods developed here provide a ready-to-use solution that can be easily implemented in laboratories worldwide, offering reproducible measurements in microfluidic-based DC, cross-laboratory comparability, and establish a framework that can be extended to different materials, potentially paving the way for future commercial solutions and clinical translation.

## 2. RESULTS AND DISCUSSION

### 2.1. THV CHIP FOR RT-DC STANDARDIZATION

Achieving standardization in RT-DC requires addressing two interdependent components: (1) the development of a mechanically and chemically stable, reusable chip platform that interfaces reliably with RT-DC instrumentation, and (2) the reproducible fabrication of microgel beads as mechanical reference particles using a robust microfluidic device. Although these two components impose distinct requirements on the respective microfluidic devices, both critically depend on the material used for chip fabrication. In this context, we investigated the fluorinated thermoplastic THV as an alternative material for both RT-DC and microgel bead production chips.

#### Monolithic THV-based chip fabrication

THV combines optical transparency, thermal processability, chemical resistance and fluorinated surface chemistry(30). Furthermore, the availability of different grades with similar chemistry but distinct melting temperatures and mechanical characteristics provides flexibility for adapting the material to different microfluidic requirements. Previous studies have reported different strategies for the fabrication of THV-based microfluidic chips, including a hybrid configuration in which a microstructured THV element was bonded to a THV layer coated onto a glass substrate (30), as well as a monolithic THV chip employing a microstructured THV element bonded to a THV sheet via thermally assisted bonding(33). For RT-DC experiments, however, the chip architecture must additionally provide a thin optical path for high-speed image acquisition while maintaining sufficient mechanical stability for handling and fluidic interfacing. In conventional RT-DC devices, the microstructured PDMS layer is bonded to an approximately 170 µm-thick glass coverslip, through which cells are imaged during passage through the constriction channel (11). Maintaining compatibility with the optical setup requires the use of a similarly thin sealing substrate. Using glass coverslips as a sealing layer in combination with THV replicas poses several challenges, primarily due to mismatch in thermomechanical properties between THV and glass. This mismatch causes the thin glass coverslip to bend during cooling after thermal bonding, making the chip fragile and difficult to mount on the microscope stage, while increasing the risk of fracture during handling, tubing insertion or clamping. To overcome these limitations, we developed a monolithic THV device composed of two layers: a 3 mm-thick THV replica containing the microfluidic pattern and an approximately 200 µm-thick THV thin sheet (Figure 1A).

**Figure 1.**
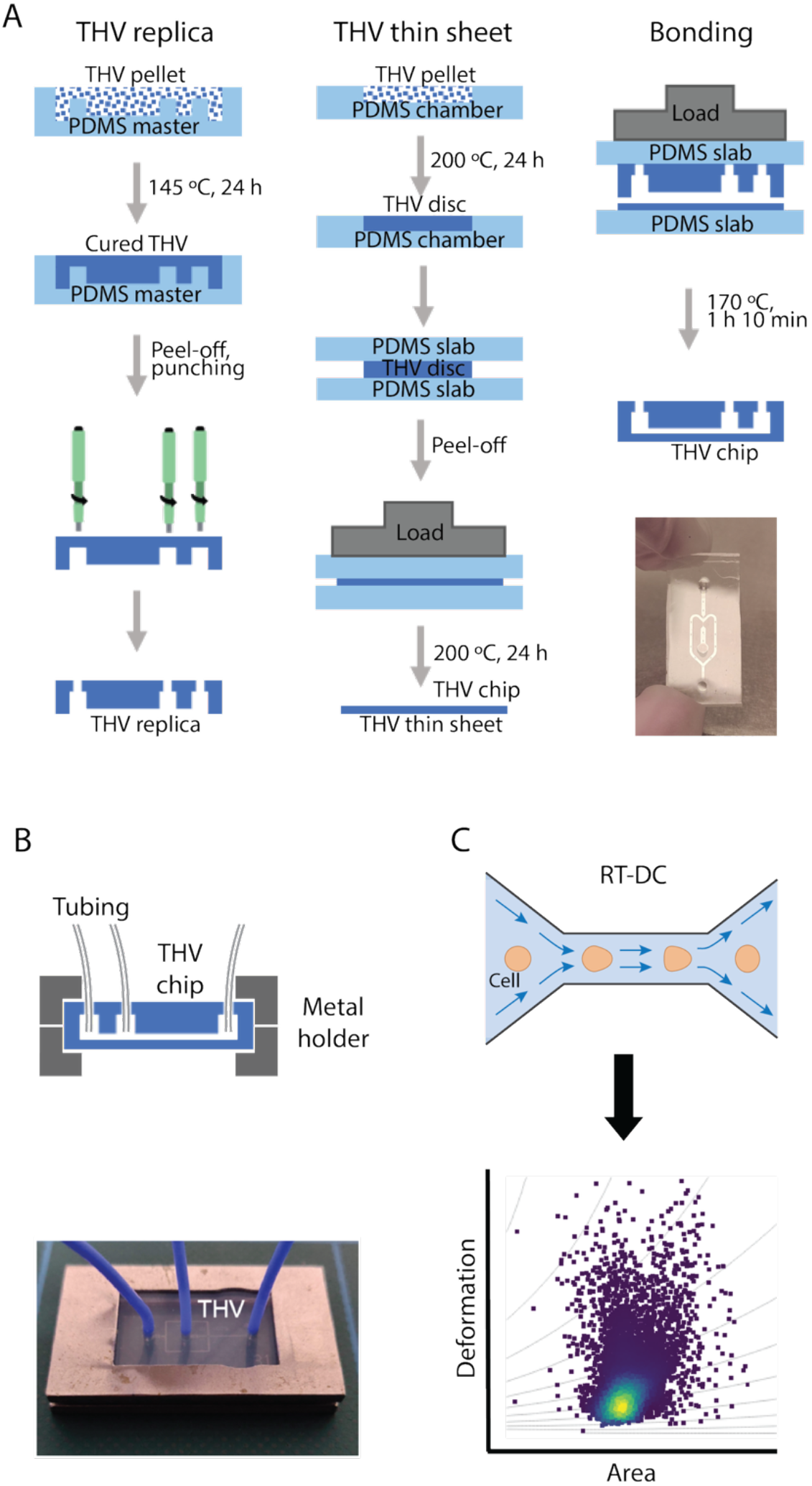
Fabrication of the THV chip for deformability cytometry. (A) Fabrication workflow. The THV replica containing the microfluidic features was produced by soft lithography using a PDMS masters. THV thin sheet was prepared by hot embossing a THV disc between two PDMS slabs, with a 5 kg weight placed on top to apply pressure. Thermal assisted bonding was then used to seal the replica to the thin sheet. (B) Schematic (top) and photograph (bottom) showing the assembly of the THV chip within a customized metal holder, designed to ensure easy and stable magnetic clamping of the chip onto the microscope stage. The tubing at the chip inlets and outlet were manually inserted into the corresponding holes. (C) Schematic of the RT-DC measurement. Cells are driven through constricted microchannels, where hydrodynamic stresses induce deformation. High-speed imaging captures the shape changes, enabling real-time quantitative analysis of cell deformation and size, which is used to calculate the cell’s Young’s modulus.

The fabrication workflow was based on replica molding of the microstructured THV layer from a PDMS master, hot embossing of the approximately 200 µm-thick THV thin sheet, and subsequent thermally assisted bonding of both layers to obtain the final monolithic THV chip (Figure 1A). Both hot embossing and bonding were performed using standard laboratory ovens and static loads applied through flat PDMS slabs, avoiding the need for previously reported heated hydraulic presses(30) or mechanically clamped bonding assemblies_(33). This provides a simple laboratory-scale route for fabricating the monolithic THV chips using equipment commonly available for soft lithography workflows. The reproducibility of the THV fabrication process was ensured by characterizing the constriction channel during the different fabrication steps using 3D optical profiler (Figure S1).

We evaluated two THV grades to balance mechanical performance, dimensional stability and optical properties: THV221GZ (THV221), characterized by a low glass transition temperature (≈5 °C) and low flexural modulus (≈80 MPa), therefore comparatively soft and compliant, and THV500GZ (THV500), which exhibits a higher glass transition temperature (≈26 °C) and flexural modulus (≈210 MPa), offering enhanced rigidity and dimensional stability. In practice, THV221 proved too soft for fabricating the thin THV layer: the 200 µm-thick sheet was extremely fragile, highly deformable and difficult to handle. In contrast, THV500 yielded a more rigid and easily handled THV thin sheet. Consequently, all subsequent chips were produced using the THV500 thin sheet combined with either THV221 or THV500 replicas, subsequently referred to as THV221/500 and THV500 chips.

Both THV221/500 and THV500 chips allowed easy interfacing with the fluidic flow control system via direct tubing fitting into the punched inlet and outlet ports, providing a watertight, leak-proof connection (Figure 1B). The bonding between the two THV layers for both chip types was found to support all flow rates used during RT-DC operation, with flow rates up to 1 µL/s. In contrast to previously reported THV devices in which tubing was fixed at the access ports using epoxy adhesive (33), the direct press-fit connection used here required no additional sealing material.

In RT-DC, cells are hydrodynamically deformed while passing through a microfluidic constriction, and their deformation is quantified from high-speed brightfield images (Figure 1C). THV-based RT-DC chips with square channel geometries of 20×20 µm^2^ and 30×30 µm^2^ (width×height) were fabricated, as these dimensions have been previously reported to support successful RT-DC measurements(11, 34). Since the dimensions of the constriction determine the hydrodynamic stresses acting on the cells, both channel geometry and image quality are critical for reliable deformation analysis. Although both THV grades are highly transparent fluorothermoplastics with low autofluorescence and high transmission across the visible spectrum, we observed that under identical illumination conditions, THV500 exhibited lower brightness values compared to THV221/500. Only THV221/500 chips produced results comparable to the gold-standard PDMS-based chips. These findings demonstrate that combining THV221 for the replica with THV500 for the thin sheet provides both good mechanical stability and optical properties suitable for microfluidic image-based cell analysis (Figure 2).

**Figure 2.**
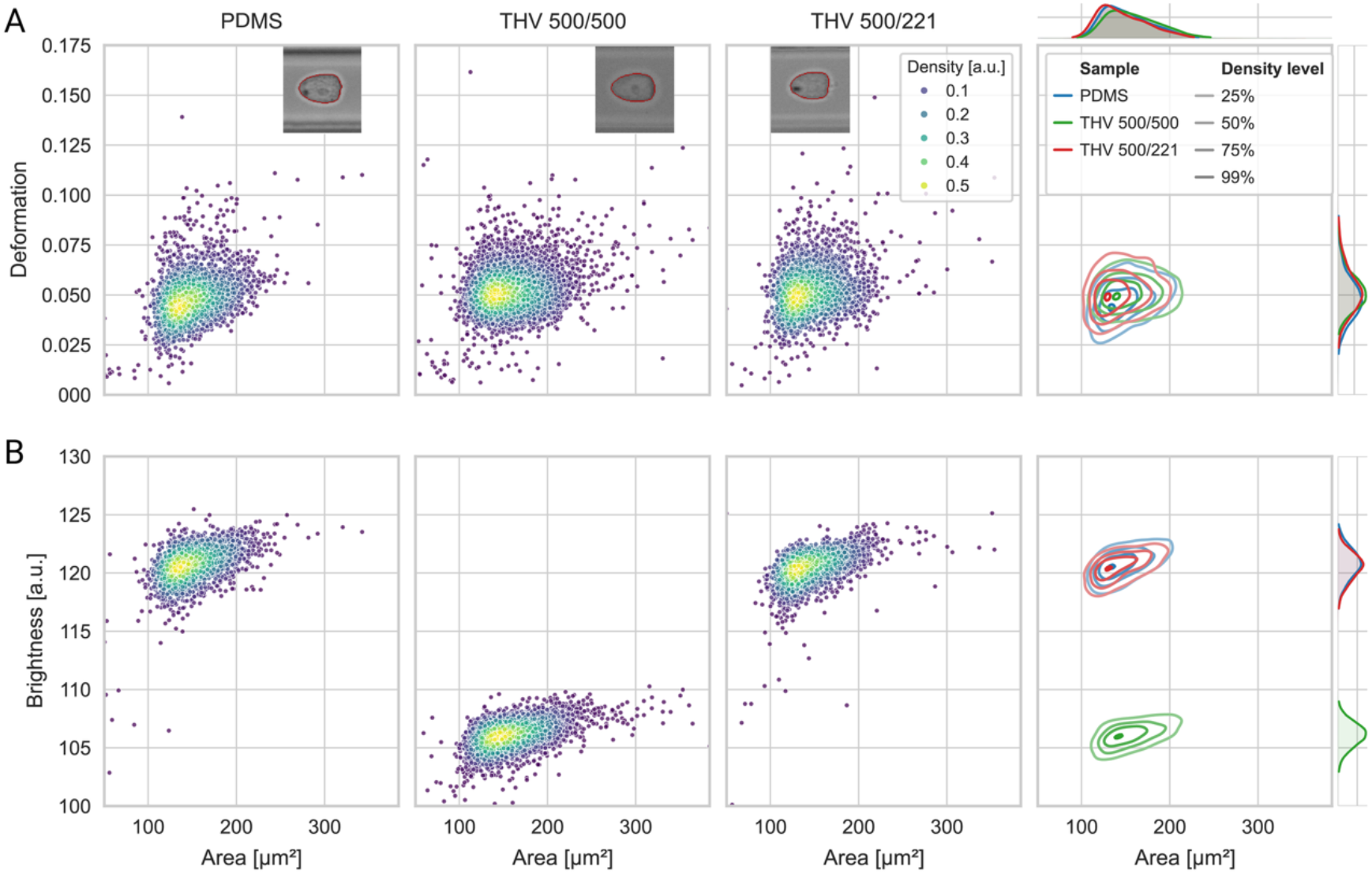
Benchmarking THV-based chips against PDMS-based chip for RT-DC. (A) Deformation and (B) brightness average versus cell area scatter plots of HL60 cells measured with RT-DC using 30×30 µm^2^ constriction channels at a total flow rate of 0.12 µL/s. The measurements were performed using chips fabricated from different materials (from left to right: PDMS-based chip, THV500/500 chip, and THV500/221 chip). Color indicates data point density. Right: Contour plots for data density levels and marginal kernel density estimate (KDE) plots. Insets in the scatter plots show representative images of HL60 cells deformed in the constriction channels, with red contours detected by the software, used to calculate cell area, deformation and brightness average.

The second component of the proposed strategy concerns the microfluidic production of PAAm microgel beads as mechanical reference particles. In addition to optical transparency and dimensional fidelity of the microfluidic geometry, the bead production chips must withstand the elevated pressures required for droplet generation and provide stable fluorophilic internal channel surfaces to support water-in-fluorinated oil emulsification without additional surface functionalization. Based on these requirements, THV500 was selected for both the THV replica and the THV thin sheet. The fabrication of the bead production chips required an additional PDMS–PDMS double-casting step to obtain a PDMS master because the master template had a different polarity from that used for the RT-DC chips. Subsequent fabrication of the THV replica, THV thin sheet and final bonded device followed the same general process used for the RT-DC chips (Figure 1A). Although the additional casting step increased the overall process length, it allowed the same original master template to fabricate both PDMS- and THV-based bead production chips. This highlights the flexibility of the fabrication process, as the same photoresist master template can be used to produce both PDMS and THV chips when required.

Subsequently, a positive photoresist was selected for the initial master to simplify fabrication and minimize the risk of dimensional variations across the different steps. This approach eliminated the need to produce an intermediate PDMS replica and silanize it to obtain the final PDMS master. The choice was also motivated by observations that silanization requires careful optimization, as inadequate treatment can affect the geometry and dimensions of PDMS replicas. These changes can become more pronounced as the replicas age, limiting the time for which they can be used as masters.

Stable water-in-fluorinated-oil droplet generation requires the continuous fluorinated phase to preferentially wet the channel walls. In PDMS-based devices, this is commonly achieved by fluorophilic surface modification, and the resulting wettability strongly influences the accessible droplet-formation regime and droplet stability (33). In contrast, THV provides a native fluorinated channel surface and has been shown to support long-term droplet operation without additional surface treatment (33). Eliminating the functionalization step is particularly relevant for reproducible PAAm bead production, as variations in coating quality or surface ageing can alter droplet breakup and consequently affect the size distribution of the resulting microgels.

The optimized THV platform combines mechanical robustness, chemical resistance, and optical transparency, making it a viable alternative to disposable PDMS chips for both RT-DC and microgel bead production. Its compatibility with rapid prototyping fabrication methods also facilitates implementation in laboratories. Furthermore, the use of more robust, monolithic chips opens up opportunities to redesign fluidic interfaces and develop new concepts around existing RT-DC technologies, with the aim of reducing processing time and operator intervention and moving towards more automated measurements. Here, we demonstrate this potential through the design of a customized acrylic interface that can be integrated with the existing RT-DC setup (Figure S2). This interface provides a more stable and secure fluidic connection, eliminating the need to repeatedly connect and disconnect tubing or manually fill and empty the tubes. Instead, samples can be easily loaded directly into the chip by pipetting them into a dedicated port.

### 2.2. EVALUATION OF HL60 CELL DEFORMATION IN THV-BASED RT-DC CHIPS

To assess the suitability of THV chips for RT-DC, we measured HL60 cells in both THV-based chips and PDMS-based chips, the current standard in RT-DC, and compared the results. This comparison aimed to determine whether differences in material properties affect flow-induced cell deformation or its detection. To this end, we directly compared three key analytical parameters: cell size, deformation, and brightness.

In RT-DC, suspended cells are flown through micron-scale constrictions where they are deformed by hydrodynamic forces, leading to controlled shape changes (Figure 1C). Cell area and deformation are quantified from high-speed brightfield images by detecting the projected cell contour as it flows through the microchannel. The deviation of the detected contour from a perfect circular shape is used as a measure of deformation, with circularity serving as a reference metric (11). Accurate contour detection is therefore critical, as it directly determines the reliability of deformation readouts and underpins the mechanical phenotyping of cells under hydrodynamic stress. Brightness is another key parameter, calculated from the grayscale pixel intensities within the detected cell contour. It reflects the cell’s optical appearance and can provide information about its internal structure, helping to distinguish between cell populations, such as different leukocyte subtypes (35). Therefore, comparing area, deformation and brightness for a given cell type across different chips provides a robust means of assessing whether THV chips can serve as a reliable alternative to PDMS chips, while offering the additional benefits of reusability and durability.

To assess this, we fabricated THV chips with a 30×30 µm^2^ deformation channel entirely from THV500 (THV500/500 chips) and compared them with PDMS chips. Cell deformation was comparable between the two chip types, with mean values of 0.049 ± 0.013 in PDMS and 0.053 ± 0.011 in THV500/500 chips (mean ± SD; Figure 2A). Cell area was likewise similar, at (151.6 ± 29.2) µm² and (159.9 ± 33.1) µm², respectively (Figure 2A, B). To quantify potential differences, we performed pairwise Kolmogorov–Smirnov and Mann–Whitney U tests for all chip combinations, together with effect size estimates (Cohen’s d and median differences with bootstrapped 95% confidence intervals, see supplementary information). The full results and the number of events per chip type (n = 2365–4830) are listed in Table S1. Owing to the large sample sizes, even minor differences reached statistical significance. However, cells in THV500/500 chips were only slightly more deformed than in PDMS chips (d = 0.29; median shift 0.0036). This shift lies within the expected inter-measurement variability for RT-DC(58), confirming that THV chips provide a reliable readout of cell deformation. In contrast, under identical optical conditions, brightness was markedly lower in THV500/500 chips, decreasing from 120.7 ± 1.7 in PDMS chips to 106.0 ± 1.4 (Figure 2B). The two brightness distributions were almost completely separated (Kolmogorov–Smirnov statistic D > 0.99; |d| ≈ 9.6). This reduction may reflect material-dependent optical effects, including differences in light transmission, reflection, scattering, and refraction at the chip interfaces, which can affect the amount of light collected by the imaging system. The resulting loss of image contrast and sharpness also affects contour detection. This likely accounts for the slightly larger cell area measured in THV500/500 chips (d = 0.26; median shift 8.3 µm²).

To mitigate this effect, we tested a hybrid THV221/500 chip, combining a THV221 replica with a THV500 thin-sheet substrate. Under the same experimental conditions, brightness recovered to 120.5 ± 1.5, nearly identical to that in PDMS chips (median difference 0.19; |d| = 0.15). Deformation 0.053 ± 0.013 was again only slightly higher than in PDMS chips (d = 0.26; median shift 0.0032). It was statistically indistinguishable from deformation in THV500/500 chips (d = −0.004 [−0.054, 0.044]; Mann–Whitney U p = 0.19), indicating that the optical differences between the two THV chips do not affect this shape-based parameter. With image contrast restored, cell area (147.8 ± 30.2 µm²) was also close to that in PDMS chips (d = −0.13; median shift −4.8 µm²). Consistent with an optical origin of the area shift, the largest area difference occurred between the two THV chip types (d = −0.38; median shift −13.1 µm²). The hybrid chip thus reproduces both the mechanical and the optical readouts of PDMS chips.

These results demonstrate that THV chips can serve as a viable alternative to PDMS-based chips when the appropriate combination of THV grades is selected. Moreover, the mechanical robustness of THV chips provides a basis for developing more reliable optical and fluidic interfaces, reducing operator intervention and simplifying sample handling through stable fluidic connections and easier sample loading (Figure S2). This also opens up opportunities to develop automated DC platforms capable of sequential measurements, automated chip cleaning, and sample loading using a pipetting robot. Dedicated protocols could coordinate sample loading, pressurization of the chamber to achieve the desired flow conditions, chip cleaning, and preparation for subsequent measurements, while data acquisition and analysis proceed in parallel. Such an approach could improve measurement reproducibility, reduce manual handling, and increase experimental throughput, in line with Prof. Jochen Guck’s vision for automated DC platforms(36), which is already being pursued through dedicated projects, AutoRAPID, in collaboration with Fraunhofer IPA in Mannheim.

### 2.3. PAAm BEADS AS MECHANICAL REFERENCES FOR DC

While the implementation of THV chips provides a pathway toward more robust and reusable chips, potentially reducing variability in measurements caused by chip-to-chip differences, reliable operation still requires validation of the measurement conditions within the microchannels. Deformable microgel beads can serve as passive mechanical probes, reporting the effective hydrodynamic stresses acting within the microfluidic channel through their deformation. However, any variability in bead size or elastic modulus can directly propagate into uncertainty in the measured bead deformation, limiting their reliability as mechanical reference standards. The ability to produce microgel beads with precisely controlled and reproducible physical properties is therefore a critical prerequisite for advancing RT-DC toward standardized and comparable operation, ultimately for enabling its broader clinical translation.

PAAm microgels are particularly well suited for this purpose owing to their tunable size and elasticity across physiologically relevant ranges (26, 37). Their widespread use in mechanobiology, especially for the validation and benchmarking of emerging mechanical phenotyping methods, makes them an appropriate material platform for establishing standardized reference particles in RT-DC (19, 38, 39). Nevertheless, despite several studies demonstrating the fabrication of PAAm microgel beads with controlled size and elasticity using diverse fabrication methods and crosslinking chemistries, achieving highly reproducible bead production remains a significant challenge (26, 37, 40). To address this limitation, we aimed at establishing a standardized reference particle production by implementing a microfluidic fabrication platform based on more mechanically and chemically stable THV chips. This platform can enable the reproducible and scalable production of PAAm microgel beads with controlled size and elasticity.

#### Fabrication of sub-10 µm PAAm microgel beads using robust THV chips

For the fabrication of microgel beads, we employed a droplet microfluidic platform (27) incorporating a THV-based flow-focusing microfluidic chip. The chip was interfaced with a pressure-based microfluidic controller (Fluigent MFCS™ EX) and two flow sensors (FS), enabling a closed-loop feedback system (Figure 3A). The flow-focusing geometry was selected for its ability to generate highly monodisperse droplets across a wide range of diameters, as droplet break-up occurs through symmetric shearing of the dispersed phase by the continuous phase at the cross-junction compared to other geometries, such as T-junction and co-flow (41–44). In flow-focusing geometries, the droplet diameter is typically on the order of the cross-junction channel width (45) and it can be slightly tuned by adjusting the relative flow rates of the dispersed and continuous phases (46). Precise control of channel dimensions and flow conditions is therefore essential for achieving consistent droplet and ultimately, microgel bead sizes.

**Figure 3.**
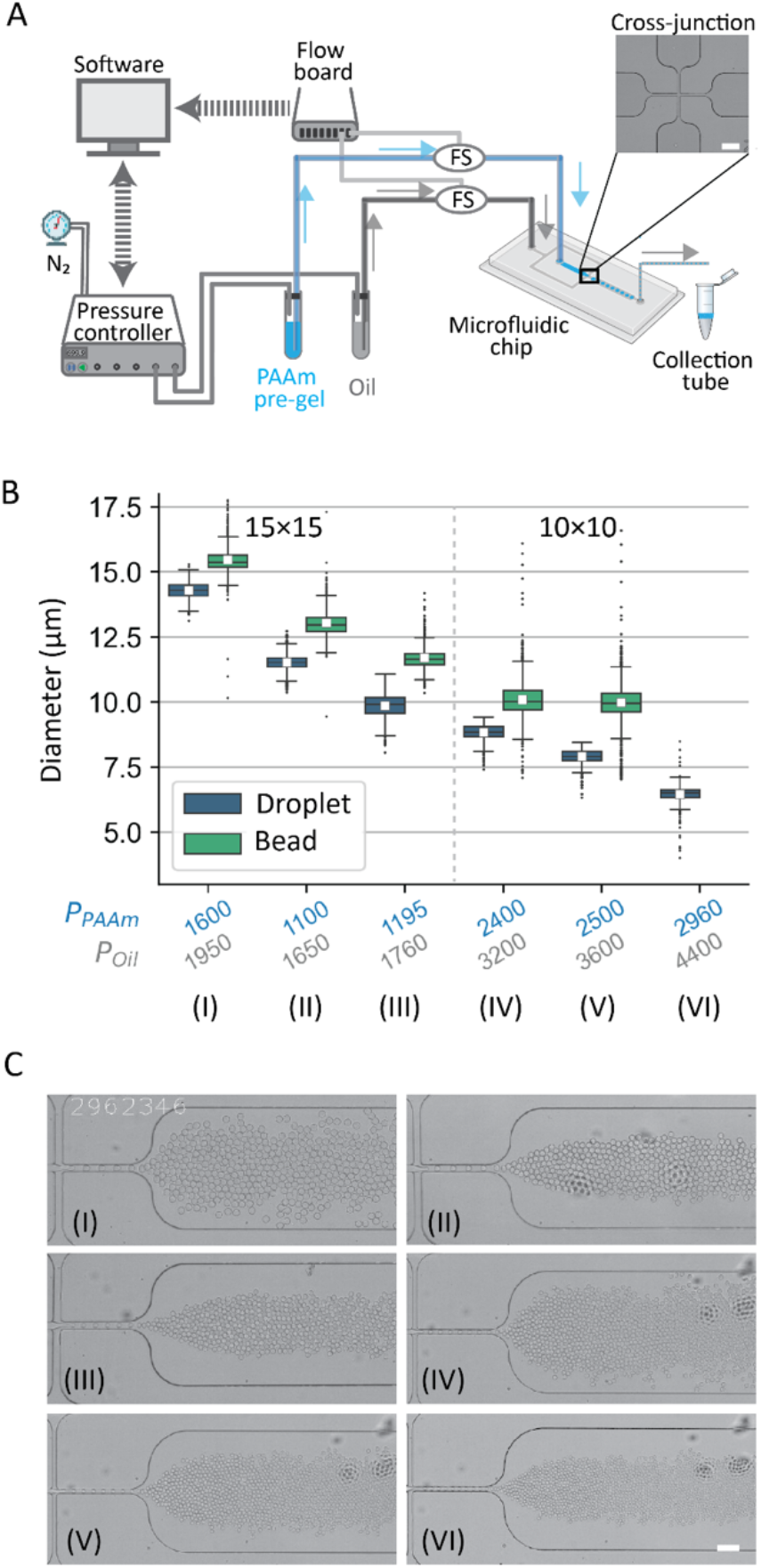
Stable production of PAAm microgel beads using THV chips. (A) Schematic of the droplet microfluidic setup used for producing PAAm microgel beads with diameters of interest in the range of 10 – 15 µm. The setup includes a pressure controller, two flow sensors (FS), two reservoirs containing the PAAm pre-gel and oil solutions and tubing to interface the chip with these components. The flow inside the chip is regulated through a closed-loop feedback system, where a flow board interfaced with software maintains constant flow rates for both the PAAm and oil solutions by adjusting the pressure applied to the two containers in real time. The generated pre-gel droplets were collected in a tube for subsequent gelation. The inset represents the cross-junction characterized by two perpendicular channels with the same width (*w*) and height (*h*). Scale bar: 100 µm. (B) Box plots showing the diameter distribution of pre-gel droplets and corresponding beads produced under six different flow conditions, under constant pressures, ((I) – (VI)) defined by varying the applied pressures to PAAm (*P*_PAAm_) and oil (*P*_oil_) solutions, using two THV chips with channel dimensions at the cross junction (w×h) of 15×15 µm^2^ and 10×10 µm^2^. Each box represents the interquartile range (IQR), the horizontal line indicates the median and the white squares represent the mean values. (C) Brightfield images during production showing PAAm pre-gel droplets corresponding to the flow conditions reported in (B). Scale bar: 50 µm.

The vials containing the continuous (oil) and the dispersed phase (PAAm pre-gel) were connected via FS and FEP tubing to respective inlets on the THV chip (Figure 1B). The oil solution contained a fluorinated oil supplemented with a surfactant to stabilize the emulsion and TEMED to catalyze the polymerization within the droplets. The PAAm pre-gel solution consisted of acrylamide (AAm, monomer), bis-acrylamide (BIS, crosslinker) and ammonium persulfate (APS, radical initiator). The concentrations of the monomer and crosslinker in the pre-gel solution are defined as the total monomer concentration (47): 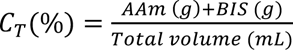 · 100, which was kept constant (*C_T_* = 5.6 %).

The introduction of both fluid phases into the chip was initiated by the application of pressures to the vials containing PAAm pre-gel solution (*P_PAAm_*) and oil solution (*P_Oil_*). At the flow-focusing cross-junction, two perpendicular streams of oil sheared the stream of PAAm pre-gel solution into monodisperse pre-gel droplets. After collection, polymerization, and washing, the polymerized PAAm microgel beads were transferred to an aqueous solution of Phosphate-Buffered Saline (PBS). As PAAm is a hydrogel material, transfer of beads into aqueous solution induces water imbibition into the polymer meshwork, leading to volumetric swelling (48). Consequently, the final microgel bead diameter exceeds that of the templating pre-gel droplet. Therefore, attaining defined microgel bead sizes requires precise adjustment of the templating pre-gel droplet diameter while accounting for the swelling behaviour.

When designing microgel beads to be used as mechanical reference for RT-DC, their diameter should be at least 2 µm smaller than the deformation channel width. This clearance helps ensure that bead deformation is driven primarily by hydrodynamic forces rather than wall compression. In addition to bead size, their elasticity should be representative of that of the cells under investigation, allowing them to deform under comparable flow conditions. In this regard, we found that a Young’s modulus of approximately 1–2 kPa is preferable. Previous PAAm microgel fabrication using PDMS-based chips reported minimum pre-gel droplet diameters of approximately 12 µm when employing a channel geometry with 15 µm width and 20 µm height under pressures of 830 mbar (dispersed phase) and 1055 mbar (continuous phase) (27). At mean elasticities of approximately 1–2 kPa, the resulting beads had mean diameters of around 18 and 15 µm, respectively. These sizes are unsuitable for 15×15 µm^2^ RT-DC channels and may also challenge reliable measurements in 20×20 µm^2^ channels due to wall-proximity effects. To enable the use of microgel beads as mechanical reference particles across different channel geometries, it is therefore necessary to expand the accessible bead size range by developing smaller microgel beads.

Reducing droplet diameter in PDMS-based chips requires high-pressure application, which typically results in *i)* PDMS channel wall deformation, leading to cross-sectional enlargement, and *ii)* transition from a stable dripping regime to a jetting regime, where the dispersed phase forms a continuous thread extending post-cross-junction before break-up (49). This transition results in heterogeneous droplet sizes (Figure S3), compromising the monodispersity. For mechanical reference particles, a narrow size distribution is essential: under identical flow conditions, larger beads experience higher hydrodynamic stresses and deform more than smaller beads. Thus, size polydispersity directly translates into deformation variability, reflecting size-dependent stress scaling rather than intrinsic material properties, introducing ambiguity in the interpretation of stress readouts.

The use of THV provides a clear advantage in this context: owing to its lower compliance and higher chemical resistance, THV chips maintain dimensional stability at elevated pressures, allowing droplet generation in the dripping regime, beyond the pressure limits typically tolerated by PDMS devices. These characteristics of THV material permit the generation of smaller yet monodisperse pre-gel droplets suitable for producing mechanical reference particles in the sub-10 µm range.

To extend the bead size range beyond the previously reported PDMS-based systems to the sub-10 µm range, we fabricated THV chips with two distinct cross-junction geometries (width×height) of 15×15 µm^2^ and 10×10 µm^2^. The 15×15 µm^2^ geometry was selected as a direct reference to previously reported PDMS-based system as well as with a consideration that it provided stable shear conditions for uniform droplet generation (27, 50), while 10×10 µm^2^ geometry was designed to obtain smaller droplet diameters, as droplet size scales with channel dimensions (46, 51).

By systematically increasing the applied pressures to PAAm pre-gel and oil solutions (conditions (I) – (III) in Figure 3B), pre-gel droplet production in a stable dripping regime was obtained using the 15×15 µm^2^ chip. The resulting pre-gel droplet diameters were obtained by analyzing the extracted frames from the videos recorded during droplet production. Under these conditions, the mean droplet diameters (*D̄*_Droplet_) in the range of (14.3 ± 0.4) μm to (9.9 ± 0.4) μm (mean ± SD) were obtained (Figure 3B). Importantly, the dripping regime was maintained at pressure application of up to approximately 3 bars without observable channel deformation (Figure 3C). Transitioning to the 10×10 µm^2^ chip geometry required a further increase in applied pressures due to increased channel resistance (conditions (IV) – (VI) in Figure 3C). Despite the elevated pressures (up to 7.4 bars), the dimensional stability of the THV channels was preserved and the droplets with *D̄*_Droplet_ between (8.8 ± 0.3) μm and (6.5 ± 0.3) μm were achieved (Figure 3B, C). Across all stable production conditions in both geometries, the coefficient of variation (*CV*, defined as the ratio of the standard deviation to *D̄*_Droplet_) remained below 5 %, confirming monodisperse droplet generation in the sub-10 µm regime (52).

After their production, the pre-gel droplets were polymerized and the microgel beads were transferred into a PBS solution and their size was analyzed using brightfield imaging. The resulting beads exhibited larger diameters than their templating droplets, as expected due to swelling of the polymer meshwork. The beads produced using the 15×15 µm^2^ chip geometry had a mean bead diameter (*D̅*_Bead_) in the range of (15.5 ± 0.5) μm to (11.7 ± 0.4) μm for conditions (I) – (III). By reducing the chip geometry to 10 ×10 µm, *D̅*_Bead_ of (10.1 ± 0.6) μm and (10.0 ± 0.7) μm were obtained for the production conditions of (IV) and (V). However, pre-gel droplets produced under production condition (VI) with *D̅*_Droplet_ of 6.5 µm did not yield polymerized beads. This result is consistent with previous reports that successful gelation of PAAm pre-gel droplets depends on the interplay between droplet diameter and APS concentration (27, 53). For droplets with a diameter of 6.5 µm, the APS concentration used here (8.25 g/L) falls below the reported critical threshold (≈9 g/L), which likely prevented their successful gelation (53).

Collectively, these results demonstrate the successful use of THV chips for high-pressure droplet microfluidics, overcoming limits of PDMS-based chips, thereby allowing smaller droplet production with a dripping break-off regime. This capacity is critical for reliably producing droplets in the sub-10 µm range, a regime that was previously inaccessible with PDMS due to its limited pressure tolerance. Importantly, we report here for the first time the homogeneous production of PAAm pre-gel droplets smaller than 10 µm, establishing a new size benchmark for microgel production.

Furthermore, THV is inherently fluorophilic, which is highly compatible with water-in-oil emulsions using fluorinated oils. Its intrinsic affinity toward fluorinated carrier oils ensures stable and reproducible droplet formation without the need for surface functionalization or plasma treatments commonly required for PDMS chips. This property enables long-term, stable and uniform bead production, even at high flow rates or pressures. This material property not only simplifies fabrication but also enhances the robustness of long-term droplet generation.

### Reproducible and continuous PAAm bead production

For PAAm microgels to serve as mechanical reference standards in RT-DC, reproducibility across independent production batches is as important as controlling bead size and elasticity in a given production run. At the microscale, free-radical polymerization within confined droplets is sensitive to fabrication conditions, and even small variations in droplet diameter or flow dynamics can influence polymer network formation and thereby alter the physical properties of the resulting microgels (27, 53). Consequently, reproducible fabrication conditions are required in addition to defined droplet diameter and pre-gel composition, which generally govern bead size and elasticity, respectively. We therefore assessed batch-to-batch reproducibility by producing pre-gel droplets with a fixed pre-gel composition (*C_T_* =5.6 %) using both the conventional PDMS-based chips and the mechanically stable THV chips with identical geometry (15×15 µm^2^) and target droplet size range. To confirm the reproducibility across different production runs, the bead diameters were determined by analyzing the bright-field microscopy images, and the elasticity was analyzed using RT-DC.

Using PDMS-based chips, three independent batches of PAAm pre-gel droplets were generated targeting droplet diameters of approximately 12–13 µm, to obtain the corresponding bead diameters below 15 µm. This size range was selected for their use as reference particles in microfluidic DC, where measurements are mostly performed using 20×20 µm^2^ channels. Reference particles below approximately 15 µm remain sufficiently separated from the channel walls, reducing wall-associated optical artifacts such as shadowing and background variation, that could compromise reliable contour detection (54). Despite having the same geometry, identical flow conditions did not yield consistent droplet generation across batches. For each production run, flow rates required readjustments to establish stable dripping regime and a desired droplet diameter, yielding droplets with *D̄*_Droplet_ ranging from (12.6 ± 0.2) to (13.4 ± 0.2) µm, with Δ*D̄*_Droplet_ of 0.8 µm (Figure 4A). ΔX refers to the difference of maximum and minimum mean values of X between batches. This need for flow adjustment reflects the chip-to-chip dimensional variability and pressure-induced wall deformation inherent to the compliant PDMS material (55). The corresponding *D̄*_Bead_ varied between (14.3 ± 0.4) µm and (14.9 ± 0.5) µm, with Δ*D̄*_Bead_ of 0.6 µm. Although the variations in droplet and bead diameter remained <1 µm, the elastic modulus of the beads showed substantial batch-to-batch variability, despite constant *C_T_*. The mean elastic modulus, *Ē*, ranged from (1.1 ± 0.3) kPa to (1.9 ± 0.3) kPa, with Δ*Ē* of 0.8 kPa (Figure 4B).

**Figure 4.**
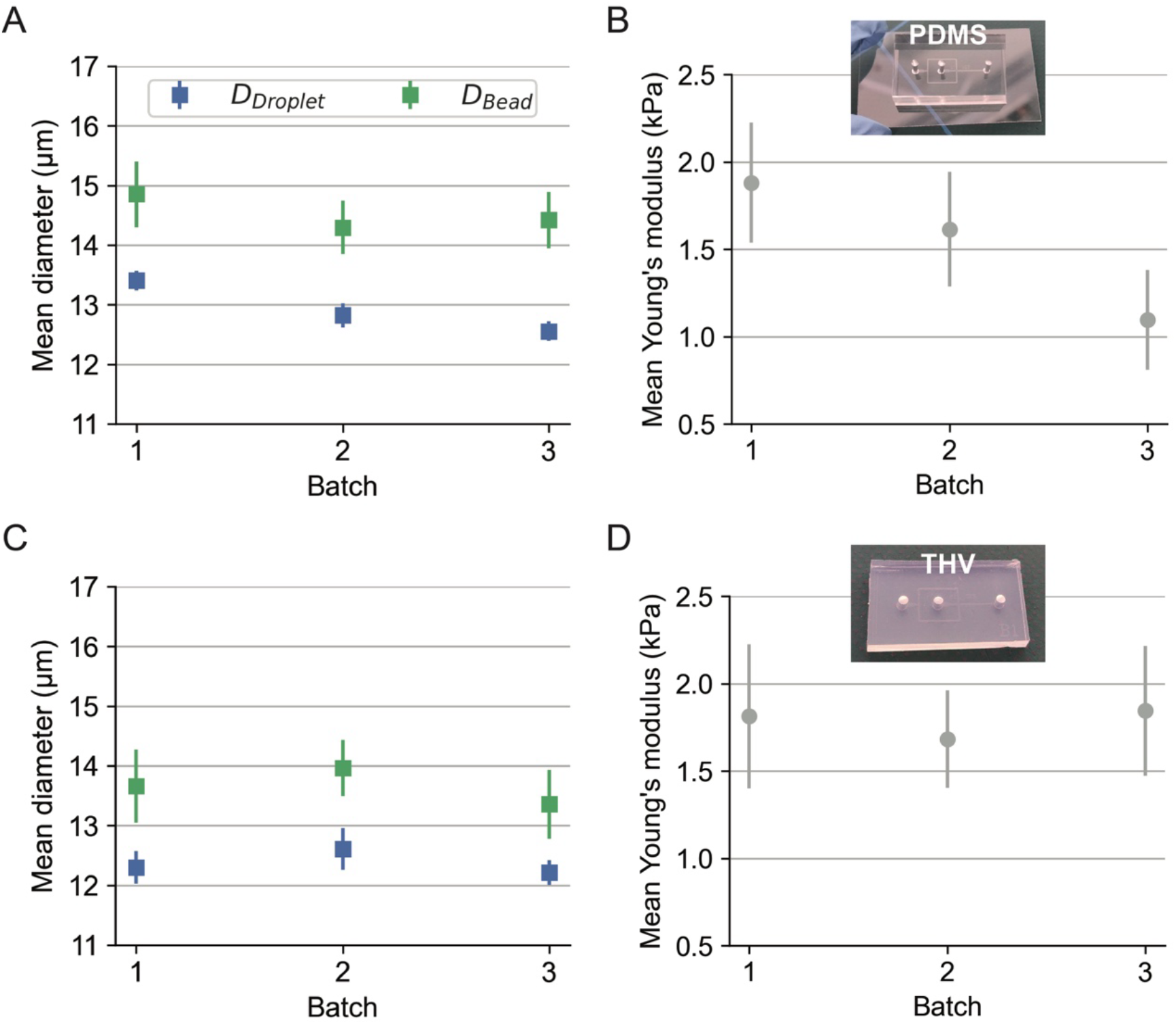
THV vs PDMS chips: assessing their performance in the reproducible production of PAAm microgel beads with controlled size and elasticity. Droplet mean diameter (blue), Bead mean diameter (green) and Young’s modulus of three independent microgel bead batches produced using (A), (B): PDMS chips and (C), (D): THV chips. Error bars indicate standard deviation.

The observed variability in the elastic modulus of the beads can be attributed to differences in flow conditions during droplet generation. Previous studies have shown that the flow conditions, especially the flow rate ratio (defined as the ratio between the flow rate of PAAm (*Q_PAAm_*) to oil (*Q_Oil_*) solutions), indirectly modulate interfacial transport of the catalyst, TEMED, which can influence the polymer network formation and resulting gel properties, such as swelling and elasticity (27, 56, 57). A lower flow rate ratio (*Q_PAAm_*/*Q_Oil_*) resulted in higher TEMED availability, leading to increased bead swelling and elasticity, and vice versa (27). Similar to this trend, in our experiments, the *Q_PAAm_*/*Q_Oil_* varied between 0.16 and 0.20 across batches, corresponding to *Ē* of 1.9 kPa and 1.1 kPa, respectively. Importantly, this deformation variation arises from material differences rather than measurement or operational fluctuations, thereby compromising the reliability of the beads produced using PDMS-based chips as mechanical references for DC validation.

To assess whether mechanically stable THV chips enable improved batch-to-batch reproducibility, three independent production runs were performed targeting droplet diameters of approximately 12–13 µm. In contrast to PDMS chip-based production, no flow rate readjustment was required across production runs. Under identical flow conditions, droplets with *D̄*_Droplet_ ranging from (12.2 ± 0.2) µm to (12.6 ± 0.4) µm, with Δ*D̄*_Droplet_ of 0.4 µm (Figure 4C) were generated. The corresponding *D̄*_Bead_ varied between (13.4 ± 0.6) µm and (14.0 ± 0.5) µm, with Δ*D̄*_Bead_ of 0.6 µm. While droplet and bead diameters showed variability < 1 µm, similar to the beads produced using PDMS-based chips, the elastic modulus showed marked improvement in consistency. The mean elasticity *Ē* ranged between (1.7 ± 0.3) kPa and (1.8 ± 0.4) kPa, with Δ*Ē* of only 0.1 kPa (Figure 4D), corresponding to mean deformation values ranging from 0.017–0.021 under identical flow conditions in RT-DC. The elimination of flow readjustments and the reduced variability in bead size and elasticity indicate that the THV chips preserve droplet break-up dynamics and interfacial transport conditions across batches, thereby supporting reproducible polymer network formation and microgel bead properties.

Collectively, these results demonstrate that the combination of mechanical stability and intrinsic interfacial properties of THV is critical for reproducible microgel fabrication. In addition to supporting high-pressure application for droplet generation without observable leakage or delamination, the fluorophilic surface of THV is preferentially wetted by the fluorinated oil, supporting stable droplet formation without surface functionalization, thereby reducing coating-related chip-to-chip variability. While PDMS-based production required batch-to-batch flow optimization, leading to substantial variability in elastic modulus, THV chips allowed for more consistent flow conditions and reduced variation in bead properties. For applications in RT-DC, where mechanical reference particles are expected to provide stable calibration benchmarks, such reproducibility is essential for ensuring that observed bead deformation differences reflect biological or operational variation rather than fabrication-induced inconsistencies.

In addition to batch-to-batch reproducibility, THV chips also supported continuous bead production under constant operating conditions and over extended operation times. Using the 15×15 µm^2^ chip geometry and fixed pre-gel composition (*C_T_* = 5.6 %), droplets were generated without manual intervention for over 130 min. Pooled analysis of droplets and beads obtained at four different production time points yielded *D̄*_Droplet_ = (12.4 ± 0.4) µm and *D̄*_Bead_ = (13.7 ± 0.5) µm (Figure S4A). Although a slight consistent decrease in droplet diameter was observed over time, the variation remained low with a *CV* of 2.6 % (Table S2). Monodisperse droplet generation was maintained under constant flow rates by a closed-loop feedback control system by actively adjusting the applied pressure during production (Figure S4B and C). The progressive pressure increase to maintain constant flow rates indicates a gradual rise in hydraulic resistance, possibly due to small debris accumulation at the filter region in the microfluidic chip or time-dependent changes in the fluid or interfacial conditions. However, the present experiments do not allow the origin of this resistance increase to be resolved and this remains to be investigated in future studies. Furthermore, the elasticity of the beads obtained from four different production time points also remained consistent, with *Ē* = (1.6 ± 0.4) kPa (Figure S4D). Additional independent experiments performed under identical conditions yielded comparable droplet diameter, bead diameter and elasticity distributions across the production period (Figure S4).

Together, these results demonstrate that THV chips support stable, intervention-free bead production over extended operation times, enabling scalable fabrication of PAAm microgel reference particles for RT-DC measurement validation, thereby supporting broader applicability in daily research workflows and clinical diagnosis.

### 2.4. RT-DC standardization using THV chips and mechanical reference beads

To confirm the feasibility of PAAm beads as mechanical references in THV chips for RT-DC, we performed measurements on blood with and without the addition of the beads in the sample and compared if the addition of the beads influences the resulting area-deformation plots.

We employed the gating strategy introduced by Toepfner *et al*. (35), using contour features like area and aspect ratio, and texture features inside the contours like average brightness and brightness standard deviation, to distinguish between the blood cell types of red blood cells (RBCs), lymphocytes, neutrophils, and monocytes. The gates for each cell type are listed in Table S3. The unfiltered data can be found in Figure S5. The unfiltered data show a larger spread of events in the sample with beads in regions that are primarily empty in the sample without beads. These events can be attributed to RBCs getting stuck behind a bead but these events can be successfully filtered by the gating strategy for individual cell types.

Figure 5A-D shows the area-deformation scatterplots for all individual cell types, comparing the samples with and without beads. It can be seen that only small shifts in the data occur between the samples. The distributions of cell area and deformation were highly similar between samples measured with and without beads across all investigated blood cell types. To quantify potential differences between samples, Kolmogorov–Smirnov tests and effect size estimates were performed. Additional details on the computed metrics and a full overview of the statistical results are provided in Table S4, which also lists the number of recorded events for each subsample.

**Figure 5.**
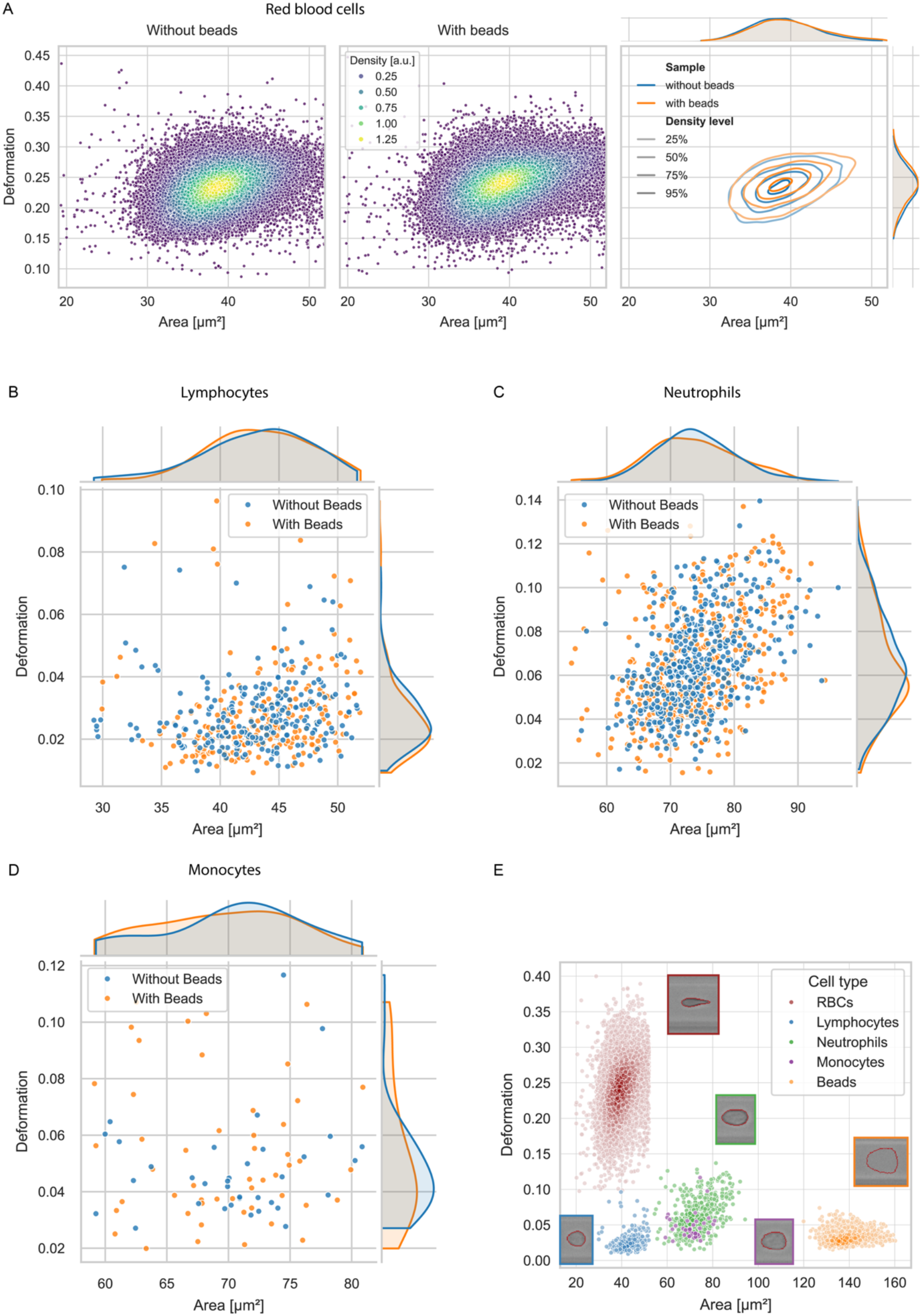
Standardization of blood RT-DC measurements in THV chips using deformable PAAm beads. Blood RT-DC measurements with and without the addition of PAAm beads: deformation vs area scatter plots for different blood cell types. (A) Scatter plots for RBCs. Color indicates datapoint density, normalized on both populations. Data shown was downsampled to 50,000 datapoints per sample. Right: Contour plots for data density levels and marginal kernel density estimate (KDE) plots. (B-D) Scatter plots with marginal KDE plots for (B): Lymphocytes, (C): Neutrophils, (D): Monocytes. (E) Combined data scatter plots for all cell types from the sample with beads. Color saturation indicates data point density. RBC data was downsampled to 30,000 data points. Insets show representative images of each cell type.

For RBCs, small but statistically detectable differences were observed (Kolmogorov–Smirnov statistic *D*=0.064 for area and *D*=0.080 for deformation; *p*<10^−170^), reflecting the very large sample size (*n*=10^5^ per condition). However, the magnitude of these differences was small, with effect sizes (Cohen’s *d*) of *d*=0.17 for area and *d*=0.18 for deformation, both below the conventional benchmark of *d*<0.2 commonly used to indicate very small effects. Consistently, the median shifts were minor relative to the measurement range, amounting to 0.57 µm² for area and 0.0062 for deformation which is within the expected inter-measurement variability for RT-DC blood measurements (58).

For white blood cells, including lymphocytes (*n*≈240), neutrophils (*n*≈470), and monocytes (*n*=35–50), effect sizes were small and their confidence intervals included zero (e.g., lymphocytes: *d*=0.08 for area and *d*=−0.07 for deformation; neutrophils: *d*=−0.06 and *d*=−0.05, respectively), suggesting no consistent differences between the two conditions. Furthermore, the bootstrapped confidence intervals for *d* extended from negative to positive values, indicating that the observed effect sizes are not statistically distinguishable from zero and that the direction of the effect cannot be resolved. Occasional statistically significant Kolmogorov–Smirnov tests (e.g., lymphocyte deformation *p*=0.034; neutrophil deformation *p*=0.015) likely reflect the sensitivity of distribution-based tests to minor shape variations rather than meaningful shifts in the central tendency.

Taken together, these results show that the addition of PAAm beads does not induce substantial changes in the measured mechanical phenotype of blood cells. Any detectable differences were small compared with the intrinsic variability of the cell populations (58).

Figure 5E shows the combined data for the sample with beads, including all cell types and the beads, showing that the beads can be detected alongside the cells when measured in a THV chip.

These results demonstrate that the incorporation of PAAm beads with a biological sample leads to reproducible results for the cell populations and the deformation information of beads can additionally serve as a mechanical validation standard.

Furthermore, the mechanical robustness of the monolithic THV chip offers opportunities beyond replacing conventional chip materials, enabling the redesign of both the fluidic interface and the microscope mounting system to achieve more standardized and reproducible measurements. Its mechanical strength allows stable and fixed mounting within a dedicated housing, while supporting repeated use following appropriate cleaning procedures between measurements (Figure S2). The chemical resistance of THV may further enable the use of a broader range of cleaning agents, including more aggressive chemicals, potentially allowing cleaning protocols to be optimized for rapid sample turnover. In combination with an integrated fluidic interface, this design could facilitate sample loading and handling, including automation through robotic pipetting systems. These features could pave the way for more sophisticated RT-DC platforms, extending high-throughput cell analysis not only to the measurement of individual samples but also to the processing of multiple samples per day. Importantly, maintaining the same chip in a fixed mounting configuration could improve measurement standardization by minimizing variations in chip geometry, fluidic connections and positioning relative to the microscope that may otherwise arise from the use of disposable chips and repeated mounting procedures.

## 3. CONCLUSION

In this work, we present an accessible strategy to improve the reliability and standardization of microfluidic deformability cytometry by combining potential reusable THV-based chips with reproducibly produced PAAm microgel beads as deformable mechanical reference particles. The THV fabrication and bonding approach enables mechanically robust chips for RT-DC measurements and stable microfluidic operation, while supporting reproducible pre-gel droplet generation and continuous production of microgel beads with controlled size and elasticity. Compared with conventional PDMS-based chips, THV offers improved mechanical and chemical robustness, enables chip reuse, and maintains optical performance suitable for reliable cell detection and image-based analysis. These properties also provide opportunities to develop novel fluidic and optical interfaces that facilitate the automation of DC workflows. The reference beads provide a means of assessing the effective mechanical environment experienced by cells, complementing conventional flow-monitoring approaches. Their application in RT-DC blood measurements demonstrates the potential of this combined platform for reliable cell mechanical phenotyping. By addressing both chip-related variability and the need for reproducible mechanical references, this approach provides a practical foundation for improving measurement consistency and comparability across experiments and laboratories. Finally, the compatibility of THV with accessible rapid-prototyping methods and scalable manufacturing, together with the potential for parallelized bead production, offers a promising route toward broader adoption and future clinical translation of microfluidic DC.

Rather than relying solely on precise fabrication tolerances or complex sensing strategies, our approach leverages material choice as a unifying solution to enable DC standardization. This work demonstrates a practical and adaptable strategy to improve the reliability and standardization of deformability cytometry, providing a framework that can be further developed through the integration of more advanced materials and technological solutions. By addressing key challenges in measurement validation and reproducibility, this approach contributes to bridging the gap between research-oriented DC applications and its future use in diagnostic settings, where standardized measurements, reliable calibration, and robust validation are essential for clinical translation.

## 4. MATERIALS AND METHODS

### Microfluidic chip design and master mold fabrication

Two microfluidic devices were fabricated for this study: an RT-DC chip and a flow-focusing geometry chip for PAAm bead production. The RT-DC microfluidic chip was designed using KLayout software and included two inlets for the sheath and the sample, respectively, and one outlet for waste collection after the measurement (11) (Figure S6A). The sheath and sample streams converge at the entrance of the measurement (constriction) channel, where hydrodynamic focusing aligns cells and/or particles along the channel centerline. This controlled positioning ensures a symmetric distribution of hydrodynamic stresses during transit through the constriction. An array of circular pillars (diameter = 20–100 µm with a gap ranging from 15–100 µm) was included after the inlet chambers to avoid clogging in the channels. RT-DC chips with geometries (width×height) 20×20 µm^2^ and 30×30 µm^2^ were fabricated to accommodate cell experiment requirements.

The master mold for RT-DC chips was fabricated via a photolithography process (SUSS MA/BA6 Gen4 Semi-automated mask aligner) using AZ12XT-20PL-10 photoresist (MicroChemicals GmbH) and included 5 chip geometries. Prior to its use, the 4” Si wafers were dehydrated at 200 °C for 10 min to remove surface moisture and improve subsequent photoresist adhesion. For the fabrication of the 20×20 µm^2^ and 30×30 µm^2^ geometries, a 20 µm and 30 µm thick layer of photoresist was spin-coated at 2000 rpm and 5000 rpms/s acceleration for 5.1 s and 2.8 s (Laurell WS-650Mz-23NPPB spin coater) on 4-inch silicon wafers, respectively. The coated wafers were soft baked at 110 °C for 3 min, followed by a UV light exposure of 200 mJ/cm2 through a chrome photomask containing the device designs. In a post-exposure step, the wafers were baked at 90 °C for 1 min and developed in a solution of AZ726 MIF developer (MicroChemicals GmbH, Germany) for 1 min and 7 s and 2 min and 35 s for the 20×20 µm^2^ and 30×30 µm^2^ geometries, respectively.

The design and master mold fabrication for PAAm microgel bead production chips are previously described by Goswami *et al.* (27). Briefly, a microfluidic device featuring flow-focusing geometry was designed using KLayout software. The device design consisted of two inlets, each for PAAm pre-gel (dispersed phase) and oil (continuous phase) solutions and one outlet for collection of the pre-gel droplets (Figure S6B). An array of circular pillars (diameter = 100 µm with a gap ranging from 15–100 µm) was included after the inlet chambers to avoid clogging in the channels. A flow-focusing junction called as a ‘cross-junction’ was designed such that the inlet channels for both solutions meet at a 90° angle. The inlet channel widths at the cross-junction were designed to be 10 µm or 15 µm for both solutions to accommodate fabrication of droplets with varying size ranges. The channel post-cross-junction gradually widened to 250 µm, further ending at the outlet chamber. In total, 13 chip designs were included for a single master mold to increase chip fabrication throughput.

The master molds were fabricated via a photolithography process (SUSS MA/BA6 Gen4 Semi-automated mask aligner) using AZ15nXT 450 cps photoresist (MicroChemicals GmbH). For the fabrication of chips with 10×10 µm^2^ and 15×15 µm^2^ (width×height) geometries, photoresist layers with thicknesses of 10 µm and 15 µm, respectively, were spin-coated on 4” silicon wafers at 2000 rpm and 5000 rpm/s acceleration for 15.3 s and 9.5 s, respectively (Laurell WS-650Mz-23NPPB spin coater). The coated wafers were soft baked at 110 °C for 3 min and exposed through a chrome photomask at UV doses of 400 mJ/cm^2^ and 450 mJ/cm^2^ for the 10×10 µm^2^ and 15×15 µm^2^ geometries, respectively. Post-exposure, the wafers were baked at 120 °C for 1 min and developed in a solution of AZ 400 K developer (1:3 v/v, developer:distilled water) for 3 min 40 s and 3 min 10 s, respectively, to realize the device structures on the master mold.

The resulting microstructures for all the master molds were characterized using an optical profilometer (KLA Zeta™-20). The master templates were silanized with 1H,1H,2H,2H-perfluorodecyltriethoxysilane (Sigma-Aldrich) in a desiccator under vacuum for 48 h to facilitate PDMS replica demolding.

### PDMS and THV chip fabrication

*PDMS chips.* The PDMS chips for both RT-DC and bead production were fabricated using a soft lithography process to replicate microstructures from their respective master molds. A PDMS base (Dow Corning Sylgard® 184) was mixed with a curing agent in a 10:1 w/w ratio, degassed, poured over the master mold and cured at 78 °C for 1 h 15 min. The PDMS replica containing microstructures was peeled off, cleaned and punched using a biopsy puncher (I.D. = 1.5 mm, Integra GmbH) to access the inlet and outlet chambers. Each PDMS device was bonded to a glass coverslip (40×24 mm^2^ thickness 2, Glaswarenfabrik, Karl Hecht GmbH & Co. KG) using air plasma treatment (Plasma system Atto, Diener electronic GmbH & Co. KG) at 75 W for 2 min. The bonded PDMS-glass chips were further incubated at 78 °C for 12 h to ensure stable bonding.

#### THV chips

The THV chips consisted of a 3 mm-thick layer containing the engraved microfluidic geometry (THV replica) and an approximately 200 µm-thick flat thin layer (THV thin sheet), sealed together by thermal bonding. For the fabrication of the RT-DC chips, two different grades of THV were used, THV221 and THV500 (3M™ Dyneon™ Fluoroplastic Granules THV 221GZ and THV 500GZ) in pellet form. For the fabrication of microfluidic chips used for bead production, only THV500 was used.

#### THV thin sheet fabrication

For the fabrication of the THV thin sheet, PDMS chambers (3 cm in diameter) were used to mold THV discs. 3 g of THV500 pellets were placed in each chamber and melted in an oven at 200 °C for 24 h. The resulting THV disc was flattened to a thickness of approximately 200 µm and a diameter of 100 mm using a custom-made hot embossing setup. In particular, the disc was sandwiched between two flat circular PDMS slabs (100 mm in diameter), with a 7 kg metal cylinder on top, corresponding to an applied pressure of 0.9 N/cm^2^. The assembly was placed inside an oven at 200 °C for 24 h. After cooling, the resulting THV thin sheet was peeled off.

#### THV chips for RT-DC

For the fabrication of the microstructured THV replica, a PDMS master was initially fabricated by replicating the master mold features using a soft lithography process. A total of 70 g of the PDMS base (Dow Corning Sylgard® 184) and curing agent were mixed in a 10:1 w/w ratio, degassed, poured over the master, and polymerized in an oven at 78 °C for 1 h 15 min. Once cured, the PDMS replica was peeled off and used as the master template for the THV replication. 40 g of THV221 pellets were uniformly distributed over the surface of the PDMS master and melted in an oven at 145 °C for 24 h. After cooling, the resulting THV replica was peeled off and the inlet and outlet chambers were punched using a biopsy puncher (I.D. 1.5 mm, Integra GmbH). The resulting microstructures were characterized using an optical profilometer (KLA Zeta™-20).

Thermal bonding between the THV replica and the THV thin sheet was achieved by softening the two layers without deforming the microstructures, while simultaneously applying uniform pressure to promote uniform contact and adhesion. This was accomplished by placing the THV sheet on top of the THV replica, positioning the assembly between the same flat PDMS slabs used previously, and placing a 5 kg metal cylinder on top, corresponding to an applied pressure of 0.6 N/cm^2^. The assembly was heated in an oven at 170 °C for 1 h and 10 min, and the bonded layers were allowed to cool to room temperature before removal. Finally, individual chips were cut out using a razor blade.

#### THV chips for bead production

For PAAm bead production, THV chips with flow-focusing cross-junction geometries of 10×10 µm^2^ 15×15 µm^2^ (width×height) were fabricated. To generate a suitable master template for THV replication, a PDMS-PDMS double casting process was employed. A PDMS replica obtained by replica molding was treated with air plasma treatment (75 W, 4 min, 0.4 mbar, Plasma Cleaner Atto, Diener Electronic) followed by silanization with 1H, 1H, 2H, 2H-perfluorodecyltriethoxysilane (Sigma-Aldrich) via vapor phase deposition under vacuum conditions in a desiccator for 12 h. The Silanized PDMS replica was employed as a mold to fabricate another PDMS replica using the same replica molding process. The resulting PDMS replica was used as the master template for subsequent THV replication. This multi-step soft lithography approach enabled the same photoresist master template to be used for fabricating both PDMS and THV chips.

For the fabrication of the microstructured THV replica, 30 g of THV500 pellets were uniformly distributed over the PDMS master template and were melted in an oven at 200 °C for 24 h. After cooling, the THV replica was carefully peeled off from the PDMS master and the inlet and outlet chambers were punched using a biopsy puncher (I.D. 1.5 mm, Integra GmbH). The resulting microstructures obtained at each fabrication step, including PDMS replica, silanized PDMS replica, PDMS master and THV replica, were characterized using an optical profilometer (KLA Zeta™-20) (Figure S1). Thermal bonding between the THV replica and the THV thin sheet was achieved following the same procedure described for RT-DC chips, but at 220 °C for 1 h and 15 min. After cooling to room temperature, bonded layers were removed from the PDMS slabs, and individual chips were cut out using a razor blade.

### Droplet microfluidic setup and PAAm microgel bead fabrication

The droplet microfluidic setup consisted of either PDMS- or THV-based flow-focussing microfluidic chip interfaced with a pressure-based microfluidic controller (FLUIGENT MFCS™ EX) and two fluid reservoirs for PAAm pre-gel and oil solutions, respectively. The system was operated via the software OxyGEN (FLUIGENT). To enable continuous flow rate monitoring and regulation during droplet production, a closed-loop feedback was integrated within the pressure-based setup by integrating two flow sensors (Flow Units, FLUIGENT) in line between the fluid reservoirs and their respective microfluidic chip inlets via FEP tubing (O.D. 1.6 mm, I.D. 250 μm, Postnova Analytics). An electronic interface module (Flowboard, FLUIGENT) facilitated the communication of the measured flow rate data to the pressure-based controller via interfacing with the commercial software. The pressure controller was connected to a nitrogen gas supply to pressurize the vials with an inert gas. For real-time imaging of droplet production, the microfluidic chip was mounted on an inverted bright-field microscope (Zeiss Axio Observer 3) equipped with a stroboscopic light (AcCellerator, ZellMechanik Dresden) and a CMOS camera (EoSens® CL, MC1362, Mikrotron GmbH).

Polyacrylamide (PAAm) microgel beads were generated following the previously reported protocol (27) with minor procedural changes. The continuous oil solution consisted of 2 %w/w of ammonium Krytox® surfactant and 0.4 %v/v N, N, Nʹ, Nʹ-tetramethylethylenediamine (TEMED) (Sigma-Aldrich) in 3M™ Novec™ 7500 (IoLiTec Ionic Liquids Technologies GmbH). The PAAm pre-gel solution was formulated by diluting 40 % acrylamide (Sigma-Aldrich), 40% acrylamide/bisacrylamide 19:1 (Sigma-Aldrich) and 10 %w/v ammonium persulfate (GE Healthcare) in 10 mM Tris buffer (pH 7.5), such that the total monomer concentration (*C_T_*) was 5.6 %w/v. Both phases were introduced into the microfluidic device by applying pressure to the respective reservoirs until complete filling of the channels was achieved and all air bubbles were eliminated.

Controlled pressure or flow rates, depending on the experiments, were imposed to establish defined flow conditions for stable droplet generation. For each flow condition, droplets were collected until 50 µL of the pre-gel solution had been consumed. Polymerization was carried out overnight in an oven at 65 °C. The polymerized microgel beads were sequentially washed by centrifugation (5000×g, 5 min) with three washes in each of the following solutions: 20 %v/v 1H, 1H, 2H, 2H-Perfluoro-1-octanol (Sigma-Aldrich) in 3M™ Novec™ 7500, 1 %v/v Span® 80 (Sigma-Aldrich) in n-hexane (Sigma-Aldrich) and 1× PBS (Dulbecco’s without calcium and magnesium, pH 7.4) (Gibco™). The final bead suspension in 1× PBS was stored at 4 °C.

For continuous bead production experiments, a THV chip with a 15×15 µm^2^ geometry and a fixed PAAm pre-gel composition with a *C_T_* = 5.6% was used. A PAAm flow rate, *Q*_PAAm_, and oil flow rate, *Q*_Oil_, of 3 μL/min and 13 μL/min were used, respectively, to produce pre-gel droplets continuously without any intervention over extended operation. The total production time was 133 min. The pre-gel droplets were collected into four vials, each corresponding to the consumption of 100 µL of PAAm pre-gel solution (*V*_PAAm_), at production times 33, 66, 100 and 133 min. The pre-gel droplets were polymerized, washed and the polymerized beads were transferred to 1×PBS as previously described.

### Biological samples

#### Blood

Capillary blood was extracted from a finger prick of a healthy donor using a 1.8 mm safety lancet (Sarstedt) and collected in an EDTA-coated tube (GK 150 EDTA 200 µL, Standrand/flat bottom, Kabe Labortechnik) and then stored on a barrel rotator at room temperature. For measurements without beads, 10 µL of blood was mixed into 190 µL of 0.6% MC-PBS carrier medium (59). For measurements with beads, 2 µL of concentrated bead solution was resuspended in 190 µL of 0.6% MC-PBS and mixed via vortexing. Then, 10 µL of blood was added to the mixture of beads and MC-PBS. Measurements were performed 90 min after blood collection. The measurements for samples with and without beads were then performed within 30 minutes to avoid effects of blood storage on the results.

#### HL60 cells

HL60/S4 cells (ATCC Cat# CRL-3306, RRID:CV-CL_II77) were cultured in RPMI 1640 medium (Thermo Fisher #A1049101) with 10% heat-inactivated fetal bovine serum in an incubator at 37 °C at 5% CO_2_. Cell density was kept between 10^5^ and 10^6^ cells/ml and subcultured every 48–72 h. Cells were seeded on the day before the experiment at a concentration of 10^5^ cells/ml per flask. On the day of the experiment, the cells were counted and the viability was checked to be >90%.

### RT-DC experiments

RT-DC measurements were performed using an Accelerator device (Zellmechanik Dresden GmbH). The samples were resuspended in 0.6 %w/w MC-PBS buffer (59), aspirated into sample tubing (I.D. 750 µm, Postnova Analytics GmbH) prefilled with the buffer using a flow rate of −2 μL/s and introduced into a THV-based RT-DC chip using a syringe pump (neMESyS 290 N, Cetoni GmbH). The deformation channel’s cross-sectional area and the total flow rate were 30×30 µm^2^ and 0.12 µL/s, respectively, for the HL60 cells and 20×20 µm^2^ and 0.06 µL/s for the blood sample. All the measurements were performed inside a chamber with controlled temperature conditions of (25 ± 0.5) °C, for no longer than 10 min, or exactly 10 min for blood samples (34). Imaging was performed using an inverted microscope (Zeiss Axio Observer Z1) with a 40× objective (EC-Plan-Neofluar, 40×/0.75; no. 420360-9900, Zeiss). Data acquisition and real-time contour analysis were performed using ShapeIn2 software (Zellmechanik Dresden) and data analysis was carried out with the open-source ShapeOut2 software (60).

Tubings for sheath and sample were filled with the MC-PBS carrier solution before connecting to the chip and then chips were filled through the sheath inlet at a flow rate of 0.1 µL/s using the syringe pump until liquid was pushed out of the sample inlet. The prefilled sample tubing was subsequently connected to the filled chip to avoid the introduction of air bubbles into the chip. The samples were pushed into the chip at a flow rate of 0.1 μL/s before setting the measurement flow rate.

For blood–bead experiments, two measurements were performed on the same sample. PAAm beads exhibit substantially lower image contrast than blood cells and therefore required a separate acquisition with adjusted background subtraction. Using the blood-cell settings produced excessive noise in bead detection. For blood measurements, the event threshold relative to the background was set to −3 (min grey value thresh = 3 in ShapeIn2), whereas for beads it was set to −1. To suppress spurious detections in bead measurements, additional size and shape filters were applied (x-size 12–16 µm, y-size 10–15.5 µm, area 110–170 µm², aspect ratio 0.8–1.8, porosity 1–1.1).

### Elasticity measurement of PAAm microgel beads

The elasticity (Young’s Modulus) of the beads was measured using RT-DC using the same setup as described before. For sample preparation, 2 µL of concentrated bead suspension was resuspended with 38 µL of 0.6 %w/w MC-PBS buffer and mixed via vortexing. The sample loading into FEP tubing followed the same procedure as described before. PDMS-based chips with a cross-sectional area of the deformation channel of 20×20 µm^2^ were used. The total flow rate was adjusted to keep the bead deformation values between 0.01 and 0.03. Data acquisition and real-time contour analysis were performed using ShapeIn2 software (Zellmechanik Dresden) while setting the min grey value thresh = -1. All measurements were performed at a controlled chamber temperature of (25 ± 0.5) °C. Data analysis was carried out with the open-source software ShapeOut2, and the Young’s Moduli of each bead were calculated using the Buyukurganci viscosity model (59) and HE-3D-FEM-22 lookup table after filtering events within a porosity range of 1.00–1.05 (61).

### Statistical analysis of single-event distributions

Conditions were compared on the distributions of single-event features (area, deformation, brightness) after applying the filters described in Methods. For each pair of conditions, events with missing values were discarded and the two groups, denoted 1 and 2, were compared as follows. Everything was computed in Python 3.12 using NumPy 2.4.2, SciPy 1.16.2 and pandas 2.3.2.

#### Kolmogorov–Smirnov statistic

We report the two-sample Kolmogorov–Smirnov statistic D = max_x |F₁(x) − F₂(x)|, where F₁ and F₂ are the empirical cumulative distribution functions of the two groups, together with the two-sided p-value (scipy.stats.ks_2samp; exact for small and asymptotic for large samples). D ranges from 0 (identical distributions) to 1 (non-overlapping distributions) and is sensitive to any difference in location, spread or shape.

#### Mann–Whitney U test

We also performed a two-sided Mann–Whitney U test (scipy.stats.mannwhitneyu, automatic selection of the exact or the tie-corrected normal approximation). It tests whether an event drawn at random from one group is equally likely to be larger or smaller than one drawn from the other, and makes no assumption about the shape of the distributions.

#### Effect sizes

Differences in means are reported as Cohen’s d, d = (x̅₂ − x̅₁) / s_p, with the pooled standard deviation s_p = √[((n₁ − 1)s₁² + (n₂ − 1)s₂²) / (n₁ + n₂ − 2)], where s₁ and s₂ are the sample standard deviations (n − 1 denominator). A positive d means that group 2 has the higher mean.

#### Median difference

To describe the shift of the typical event independent of outliers and skewness, we report Δ_med = median(x₂) − median(x₁), in the units of the respective feature.

#### Confidence intervals

95% confidence intervals for d and Δ_med were obtained by a nonparametric bootstrap. In each of 2000 iterations both groups were resampled independently with replacement to their original size, and the statistic was recomputed. The interval is given by the 2.5th and 97.5th percentiles of the bootstrap distribution (fixed random seed 69).

#### Interpretation

Each condition was measured once, so no replicate measurements were available, and the groups consist of thousands of events from a single run. The tests and confidence intervals therefore describe differences between the measured distributions and reflect event-level sampling variability only. They do not account for run-to-run or sample-to-sample variability. With these sample sizes, p-values become vanishingly small even for negligible differences, so we base our conclusions on the effect sizes (D, d, Δ_med) and their confidence intervals. p-values are reported uncorrected for multiple comparisons.

## DATA AND CODE AVAILABILITY

The data published in this study are available from the authors upon request.

## AUTHOR CONTRIBUTIONS

Conceptualization: R.G., S.G.; Investigation: R.G., F.R., S.G.R., S.G.; Methodology: R.G., F.R., S.G.R., S.G.; Data curation: R.G., F.R., S.G.; Formal analysis: R.G., F.R., S.G.; Validation: R.G., F.R., S.G.R., A.R.B., S.G.; Visualization: R.G., F.R., S.G.R.; Writing (original draft): R.G., F.R., S.G.R., S.G.; Writing (review and editing): all authors; Funding acquisition: S.G., J.G.; Supervision: S.G., J.G., A.R.B.; Project administration: S.G., J.G.

## ACKNOWLEDGMENTS

The authors thank the Mechanical Workshop at the Max Planck Institute for the Science of Light for the fabrication of the chip holders and the acrylic interface used for the THV chips, with particular thanks to Maksim Schwab. Special thanks are also extended to Sulaiman Khan for his support with the design revisions and coordination of the acrylic interface fabrication. The authors thank Parth Patel, Mahi Muraleedharan and Thamjeed Shaik from the Core Facility Lab-on-a-Chip for technical support in producing the master templates, PDMS-based chips and beads and Cornelia Liebers for preparation of the 0.6% MC-PBS solution. This work was supported by the AutoRAPID project, between MPL and Fraunhofer IPA in Manneheim, jointly funded by the Max Planck Society and the Fraunhofer Society, the European Union’s Horizon 2020 research and innovation programme under grant agreement No. 953121 (FLAMIN-GO) and the Max Planck Society through funding to J.G. The authors dedicate this work to the memory of Prof. Jochen Guck (19.01.1973 – 03.10.2025). His passion, dedication, critical thinking, open-mindedness and supportive attitude will remain an enduring source of inspiration. We are deeply grateful for his enthusiasm, encouragement, vision and the privilege of having worked with him. Thank you, Jochen. You will be greatly missed.

## Declaration of generative AI and AI-assisted technologies in the writing process

During the preparation of this work, the authors used ChatGPT (OpenAI) to improve the language and readability of the manuscript. After using this tool, the authors reviewed and edited the content as needed and take full responsibility for the content of the publication.

