## Supplementary Information for "Towards Standardized Microfluidic Deformability Cytometry: Robust Chips and Microgel Reference Beads"

[*] Corresponding author: sgirardo@ethz.ch

### Supplementary Figures

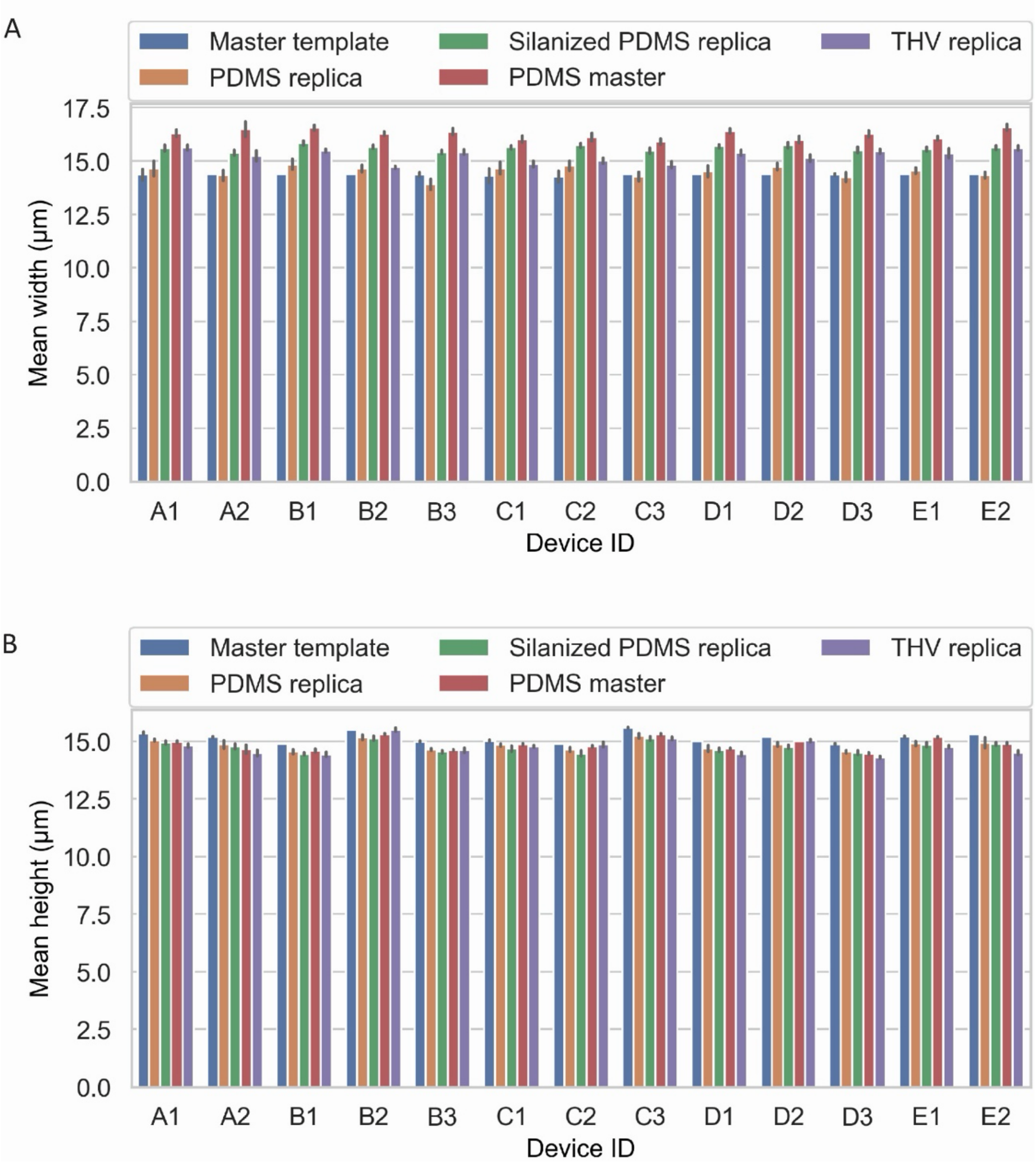



**Figure S1. Replication fidelity of microfabricated elements in THV chip production.** The replication fidelity was analyzed starting from a master template, which included 13 chip geometries (identified here by chip ID) on a 4” silicon wafer. A channel with a target width of 15 μm on the photomask used to produce the master template by photolithography was analyzed, and spin-coating parameters were optimized to achieve a channel height of approximately 15 μm. A) Bars showing channel mean widths and B) mean heights for the master template (blue), PDMS replica (orange), silanized PDMS replica (green), PDMS master (red), and THV replica (purple) measured by using white-light interferometry. Error bars represent the standard deviation.

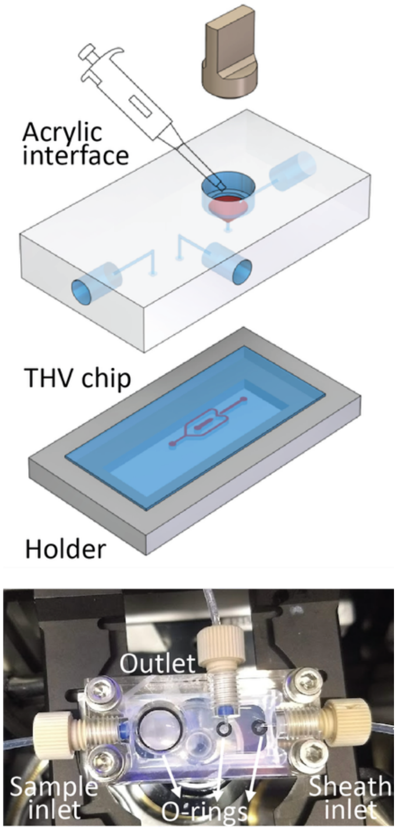



**Figure S2. Enabling easy sample loading into THV chips for standardized and reliable RT-DC measurements.** The THV chip was mounted onto the RT-DC microscope stage using a customized assembly consisting of a metal holder and an acrylic interface. The acrylic interface was designed to integrate all fluidic connections. Commercial ferrules and nuts were used to securely connect the tubing from the syringe pump module, allowing precise control of the sheath and sample flow rates, as well as connection of the outlet tubing for sample collection after measurement. This configuration eliminates the need for manual tubing connection and removal between consecutive measurements. A dedicated sample port allows direct sample loading by pipetting. Once the sample has been loaded, the port can be closed with a cap, directing the flow through the sample inlet and into the chip. Three O-rings are positioned at the acrylic/THV interface, two at the chip inlets and one at the outlet, to guarantee a watertight connection and prevent leaks after assembly. The chip holder is secured to the acrylic interface using screws, providing stable mounting on the microscope stage. Here, the aim is to present the initial design concept, which can be readily reproduced and implemented in other laboratories. The functionality and potential of this approach are demonstrated in greater detail in a companion paper, also submitted to this special issue, describing the development of a fully automated deformability cytometry (DC) platform. This platform was developed through the AutoRAPID project, a collaboration between MPL and Fraunhofer IPA in Mannheim, Germany, with strong support from Prof. Jochen Guck.

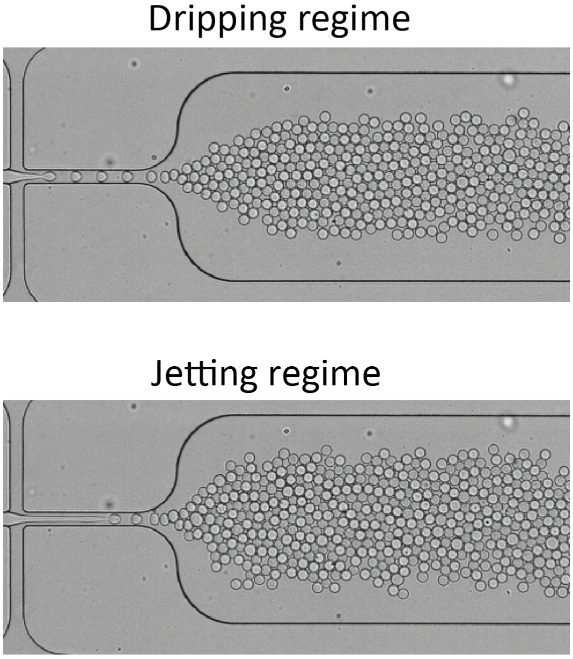


**Figure S3. PAAm pre-gel droplet production under different regimes.** Brightfield images of droplet break-off under dripping and jetting regimes. Under the dripping regime, the stream of PAAm pre-gel solution is pinched off by two perpendicular streams of oil solution at the cross-junction region, resulting into stable and monodisperse droplet generation. In contrast, under the jetting regime, the PAAm pre-gel stream is extended further downstream in the cross-junction region that leads to unstable and polydisperse droplet generation.

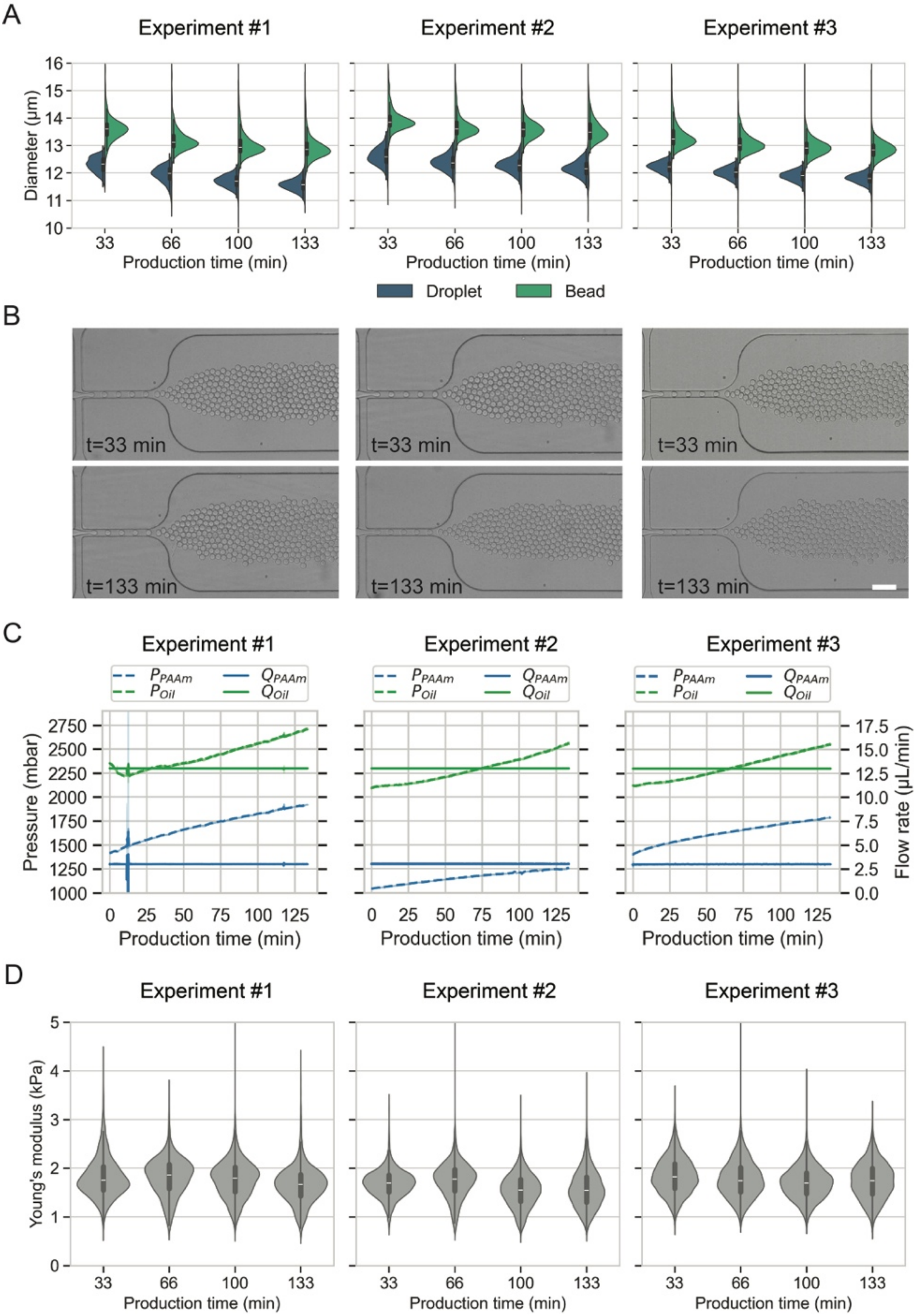


**Figure S4. Continuous and reproducible production of PAAm microgel beads in a THV chip via a closed-loop feedback control system.** A) Violin plots representing the diameter distributions of droplets (blue) and beads (green) for three independent experiments. In each experiment, pre-gel droplets were produced using a $C_T$ = 5.6 %, 15×15 $µm^2$ THV chip, $Q_{PAAm}$ = 3 µL/min and $Q_{Oil}$ = 13 µL/min.

The produced droplets were collected at 33, 66, 100, and 133 min, and size distributions of the droplets and the corresponding beads were analyzed. B) Representative bright-field images of pre-gel droplet production at production times of 33 and 133 min for each experiment. Scale bar: 50 µm. C) Automatic pressure adjustments of PAAm pre-gel ($P_{PAAm}$) and oil ($P_{Oil}$) solutions to maintain constant $Q_{PAAm}$ and $Q_{Oil}$ over the entire production time. The lines represent the mean values, while the shaded bands indicate standard deviations across all data points within each 1-min bin. D) Violin plots representing Young’s modulus distribution of the beads over production time for three independent experiments analyzed using RT-DC. In each violin plot, the inner box plot depicts the median (white line), interquartile range (black box) and potential outliers (black line extending from the box).

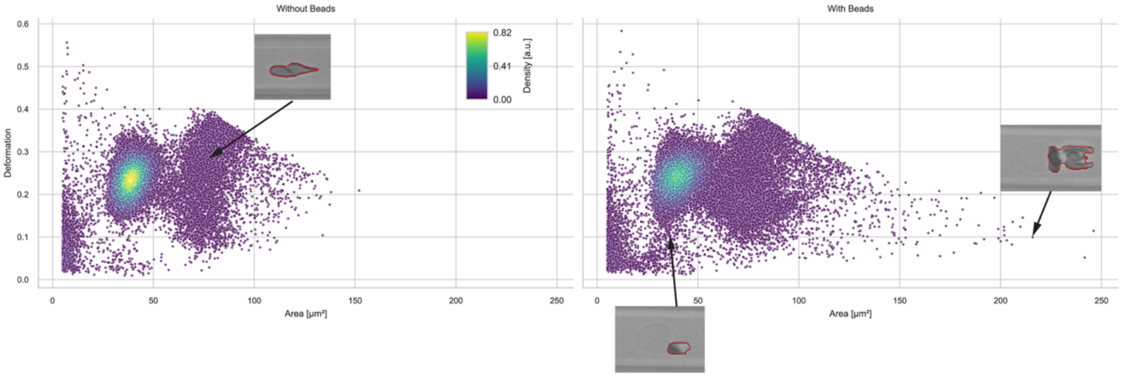


**Figure S5: Unfiltered scatterplots for RT-DC blood measurements with and without the addition of PAAm beads.** The data were downsampled to 60,000 data points per sample. Colors indicate data point density computed with KDE. Insets show representative event images for the data populations that don’t correspond to the major blood cell types that are acquired by gating strategies, as described in the main text. Total sample sizes: Without Beads $N$= 749,746; With Beads $N$= 760,616.

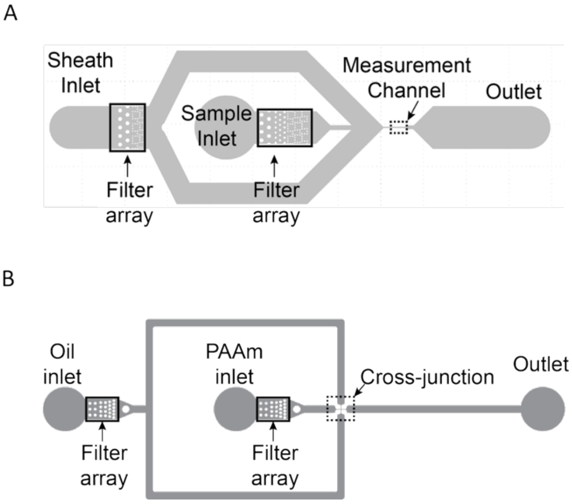


**Figure S6. Microfluidic chip designs for RT-DC and PAAm microgel bead production.** A) Schematic of an RT-DC chip designed using KLayout software. The design includes two inlets for sheath and sample solutions, followed by a filter array of circular pillars with diameters of 20–100 µm and gaps varying between 20 and 100 µm. Both the sheath and sample channels converge into a measurement channel where the cell imaging is performed. Two different measurement channel widths of 20 µm and 30 µm were designed to accommodate cell experiment requirements. Lastly, an outlet channel was included for waste collection. B) Schematic of a bead production microfluidic chip, including two inlets, each for oil and PAAm pre-gel solutions, followed by an array of circular pillars with 100 µm in diameter and gaps ranging from 15–100 µm. Both the inlets converge at 90°angle at a flow-focusing region called a ‘cross-junction’, where the widths of both inlet channels were designed to be 10 µm and 15 µm to support the production of droplets of varying size ranges. The post-cross-junction channel included an outlet for the collection of produced pre-gel droplets.

### Supplementary Tables

**Table S1: Pairwise comparison of PDMS, THV 500/500 and THV 500/221.** Kolmogorov–Smirnov statistic D with KS and Mann–Whitney U p-values, Cohen’s d and median difference (each with 95% bootstrap CI), and event numbers per group (nA, nB) for area, deformation and brightness. Effect sizes are B − A for each comparison “A vs B”. Events were filtered to area 50–400 $\mu m^2$ and porosity 1.0–1.05. p-values are uncorrected.

| comparison | variable | KS_stat | KS_pvalue | MWU_pvalue | Cohens_d | Cohens_d CI_low | Cohens_d CI_high | Median_diff | Median_diff CI_low | Median_diff CI_high | size_a | size_b |
|---|---|---|---|---|---|---|---|---|---|---|---|---|
| **PDMS vs THV500/500** | **area_um** | 0.110171 | 3.09E-17 | 1.77E-25 | 0.262562 | 0.215407 | 0.309619 | 8.349304 | 6.380204 | 10.14883 | 2365 | 4830 |
| | **deform** | 0.164932 | 3.59E-38 | 6.55E-42 | 0.287957 | 0.236265 | 0.343801 | 0.003596 | 0.003 | 0.004167 | 2365 | 4830 |
| | **bright_avg** | 0.996626 | 0 | 0 | -9.58153 | -10.3364 | -8.89815 | -14.6531 | -14.7301 | -14.58 | 2365 | 4830 |
| **PDMS vs THV500/221** | **area_um** | 0.083601 | 9.74E-08 | 1.92E-08 | -0.12677 | -0.18564 | -0.06905 | -4.7699 | -7.15485 | -2.78244 | 2365 | 2427 |
| | **deform** | 0.134445 | 2.44E-19 | 2.05E-23 | 0.259589 | 0.205382 | 0.318344 | 0.003227 | 0.002592 | 0.003947 | 2365 | 2427 |
| | **bright_avg** | 0.084719 | 6.19E-08 | 3.9E-10 | -0.14899 | -0.21072 | -0.08893 | -0.18658 | -0.27511 | -0.09857 | 2365 | 2427 |
| **THV500/500 vs THV500/221** | **area_um** | 0.173422 | 6.64E-43 | 4.36E-60 | -0.37731 | -0.42653 | -0.33062 | -13.1192 | -15.2275 | -11.1226 | 4830 | 2427 |
| | **deform** | 0.061137 | 1.07E-05 | 0.192049 | -0.00354 | -0.05439 | 0.044025 | -0.00037 | -0.00084 | 0.000236 | 4830 | 2427 |
| | **bright_avg** | 0.997528 | 0 | 0 | 9.827559 | 9.224982 | 10.50434 | 14.46654 | 14.39823 | 14.54061 | 4830 | 2427 |

**Table S2: Analysis of PAAm microgel beads produced using $C_T$ = 5.6 % and THV chip with 15×15 $\mu m^2$ geometry for three independent experiments reported in Figure S4.** Mean and relative standard deviations of droplet diameter, bead diameter and Young’s modulus with the mean, standard deviation and coefficient of variation (CV) for each experiment are reported.

| Parameter | Production time (min) | Experiment 1 | Experiment 2 | Experiment 3 |
|---|---|---|---|---|
| **Droplet diameter (μm)** | 33 | 12.30 ± 0.28 | 12.61 ± 0.35 | 12.22 ± 0.21 |
| | 66 | 11.94 ± 0.29 | 12.37 ± 0.30 | 12.01 ± 0.20 |
| | 100 | 11.71 ± 0.26 | 12.27 ± 0.29 | 11.88 ± 0.20 |
| | 133 | 11.58 ± 0.32 | 12.16 ± 0.29 | 11.81 ± 0.21 |
| | Mean ± SD | 11.88 ± 0.32 | 12.35 ± 0.19 | 11.98 ± 0.18 |
| | CV | 2.55 | 1.66 | 1.48 |
| **Bead diameter (μm)** | 33 | 13.66 ± 0.61 | 13.96 ± 0.47 | 13.36 ± 0.58 |
| | 66 | 13.22 ± 0.49 | 13.74 ± 0.52 | 13.06 ± 0.53 |
| | 100 | 13.05 ± 0.51 | 13.60 ± 0.39 | 12.88 ± 0.56 |
| | 133 | 12.94 ± 0.47 | 13.53 ± 0.56 | 12.71 ± 0.81 |
| | Mean ± SD | 13.22 ± 0.32 | 13.71 ± 0.19 | 13.00 ± 0.28 |
| | CV | 2.32 | 1.35 | 2.13 |
| **Young’s Modulus (kPa)** | 33 | 1.81 ± 0.41 | 1.68 ± 0.28 | 1.84 ± 0.37 |
| | 66 | 1.82 ± 0.39 | 1.75 ± 0.36 | 1.77 ± 0.38 |
| | 100 | 1.78 ± 0.39 | 1.54 ± 0.34 | 1.70 ± 0.33 |
| | 133 | 1.66 ± 0.38 | 1.57 ± 0.39 | 1.74 ± 0.38 |
| | Mean ± SD | 1.77 ± 0.07 | 1.64 ± 0.10 | 1.76 ± 0.06 |
| | CV | 4.02 | 5.34 | 3.35 |

**Table S3**: Filter gates for different blood cell types and beads for the results shown in Figure 5. The minimum and maximum values refer to the parameter names as denoted in the original files, used for analysis with the python package dclab for RT-DC analysis. Empty cells indicate that no particular value was set and instead the min or max value of the population was used.

| Cell type | area_ratio min | area_ratio max | area_um min | area_um max | aspect min | aspect max | bright_avg min | bright_avg max | bright_sd min | bright_sd max | inert_ratio_raw min | inert_ratio_raw max |
|---|---|---|---|---|---|---|---|---|---|---|---|---|
| **RBCs** | 1 | 1.40 | 19 | 52 | 1.2 | 13 | 100 | 132.5 | 5 | 32 | 2 | 25 |
| **Lymphocytes** | 1 | 1.12 | 29 | 52 | 0 | 1.8 | 126 | 139.0 | 5 | 10 | - | - |
| **Neutrophils** | 1 | 1.10 | 52 | 100 | 0 | 2 | 119 | 256.0 | 11 | 16 | - | - |
| **Monocytes** | 1 | 1.15 | 59 | 82 | 0 | 2 | 127 | 256.0 | 4.5 | 9 | - | - |
| **Beads** | 1 | 1.07 | - | - | - | - | - | - | - | - | - | - |

**Table S4: Statistical comparison of cell area and deformation between RT-DC blood samples measured with and without PAAm beads**. The distributions of cell area and deformation were compared for each blood cell type using the Kolmogorov–Smirnov (KS) test and Cohen’s d effect size. The KS statistic and corresponding p-value quantify differences between the full empirical distributions of the two conditions. Cohen’s d and its bootstrap 95% confidence interval (Cohens d CI_low, Cohens d CI_high) provide a standardized measure of the magnitude of the difference between groups. Median differences (ΔMedian) and their bootstrap 95% confidence intervals (ΔMedian CI_low, ΔMedian CI_high) are reported in the original measurement units. Sample sizes for the conditions without beads (N group_a) and with beads (N group_b) are given for each comparison. For successful computation for the KS test, the RBC samples were subsampled to $10^5$ data points, each. The total sample size for the RBC populations were: Without Beads $N$=626,166; With Beads $N$=573,096.

| Cell type | variable | KS statistic | KS p-value | Cohens d | Cohens d CI_low | Cohens d CI_high | ΔMedian | ΔMedian CI_low | ΔMedian CI_high | N group_a | N group_b |
|---|---|---|---|---|---|---|---|---|---|---|---|
| **RBCs** | **Area** | 0.06367 | 1.2E-176 | 0.168876 | 0.160042 | 0.177286 | 0.574604 | 0.517143 | 0.632065 | 100000 | 100000 |
| | **Deformation** | 0.08030 | 6.9E-281 | 0.184472 | 0.175962 | 0.193062 | 0.006235 | 0.00586 | 0.006581 | 100000 | 100000 |
| **Lymphocytes** | **Area** | 0.049609 | 0.907961 | 0.077917 | -0.1086 | 0.259789 | -0.34476 | -1.32159 | 0.97683 | 239 | 237 |
| | **Deformation** | 0.129089 | 0.033560 | -0.06748 | -0.24697 | 0.107261 | -0.00202 | -0.00457 | 3.87E-05 | 239 | 237 |
| **Neutrophils** | **Area** | 0.082338 | 0.076196 | -0.05694 | -0.18424 | 0.073339 | -0.31603 | -1.14922 | 0.603333 | 460 | 482 |
| | **Deformation** | 0.100992 | 0.014927 | -0.0505 | -0.18109 | 0.076593 | -0.00371 | -0.00708 | -1.1E-05 | 460 | 482 |
| **Monocytes** | **Area** | 0.185714 | 0.420042 | -0.17041 | -0.62298 | 0.258372 | -1.12048 | -4.53938 | 1.781273 | 35 | 50 |
| | **Deform** | 0.202857 | 0.317126 | 0.23937 | -0.1882 | 0.650291 | 0.002875 | -0.00708 | 0.013423 | 35 | 50 |
